# ArborSeg: annotation-free 3D segmentation and analysis of arborized cells in whole brains

**DOI:** 10.64898/2026.12.10.772992

**Authors:** Gage Bonner, Arin R. Rinvelt, Kashika Mahajan, Isabella Peetz, Alexandra M. Fister, Michael Muller, Megan Jandy, Nicholas Karagas, Noelle Cataldo, Jeremy M. Bohl, Austin Ferro, Katherine Prater, Anita Bhattacharyya, Marielena Sosa, Anna L. Vlasits, Lucas Cheadle, Juan C. Caicedo, Elizabeth M. Haynes

## Abstract

Tissue clearing has been rapidly adopted by neuroscience labs to understand neuronal activity, cell-cell relationships, and regional variation in the whole brain. Imaging of whole brains or bodies now results in multi-terabyte scale imaging data volumes. Few solutions exist to process very large image data and to segment cells with complex arborized morphologies without time-intensive manual annotation or training. To address this gap, we developed ArborSeg, an open-source toolkit powered by a compact deep learning-based model trained entirely on synthetic data. ArborSeg is designed to be agnostic to cell type and microscopy technique, and works on small and large data. Here we show the ability of ArborSeg to segment neurons and glia across diverse multi-scale, multi-species datasets. It outperforms a broad panel of existing tools with no manual annotation of the training volumes, and provides support for the strength of models trained on synthetic data.

## 1 Introduction

Arborized cells (neurons and glia) dominate the cellular composition of the brain. For glia, particularly astrocytes and microglia, the extent of their arborized morphology is also associated with functional changes and cellular state ^1–6^. Furthermore, cells in the brain communicate across long distances and exhibit regional variations in transcriptomic state and behavior, underscoring the need to study the brain as a whole organ ^1–3,7–9^. Tissue clearing has made acquisition of such whole brain and body datasets routine, resulting in tera- to petabyte-scale image data. Extracting useful quantitative information from these datasets can be difficult or impractical for many labs, given the data size and necessary computing power. Additionally, many existing cell analysis strategies rely only on detection of cell bodies, and cannot report detailed morphological data like branch number or cell volume, hindering study of arborized cells. This is partially because the ability to segment or trace cells with complex morphologies has not kept pace with imaging technologies. Unlike blob-like nuclei, the delicate highly branched structures of glia are laborious and error-prone to annotate manually, even for experts. For example, microglia, the brain’s innate immune cells, can extend dozens of processes across 40-50 microns in Z, and some of these fine processes may only be slightly more intense than the background. To fully annotate such a complex arbor can take hours of painstaking manual tracing, and the results can be highly variable between annotators. Manual annotation is therefore a considerable bottleneck for large-scale analysis. A variety of classical and deep-learning based approaches have been used to overcome this bottleneck, but no existing generalist tool to date can provide accurate individual 3D segmentations and per-cell morphologies for arborized cells across whole brain datasets.

Automated tools that can be used to segment cells in large volumes generally fall into three approaches. The first are tools that require precise rules for how to segment a cell. They may use simple intensity thresholding ^10–17^ or a variety of algorithmic approaches, especially those that enhance tube-like processes ^18–26^. These methods can fall short when a fixed intensity threshold leads to fragmenting of dim branches or merging of neighboring cells, and often require extensive tuning per dataset. A second approach is to use pretrained generalist deep learning models such as Cellpose, StarDist, and Omnipose, which are often applied off-the-shelf ^27–32^. However, these models were trained largely on cells and nuclei without long, branching processes which leads them to struggle on arborized cells that radiate and rebranch. A third approach is to utilize tools that are purpose-built for branched structures or arborized cells. These often rely on deep learning models and require extensive training data and computing resources. Examples of this approach include MouseMapper, which resolves peripheral nerve bundles and immune-cell populations across the entire mouse body ^33^, and a broader family of whole-brain pipelines for cleared tissue and brain slices ^32,34–39^. These tools achieve impressive results, but still depend on hand-annotated images as training data and can be highly specialized to a particular stain or workflow. None of the current approaches provides a single model that can easily generalize to a new marker, species or microscope.

Synthetic training data can bypass the annotation bottleneck. Synthetic data is easy to generate compared to real microscopy images, but the tradeoff is a “domain gap”, i.e. that it may not be sufficiently realistic. *Domain randomization* addresses that gap by training on deliberately non-photorealistic data and aggressively varying the parameters used to generate this data, such that “the real world may appear to the model as just another variation” ^40^. In biomedical imaging the same principle underlies contrast- and resolution-agnostic segmentation without retraining ^41^. Synthetic data has been applied to both cells and branched structures, but only to compact, roughly round objects such as nuclei ^42^ or to vessel networks segmented as one connected structure rather than as separate cells ^43–46^. None of these systems produces per-cell instances of branched cells.

There is a pressing need for user-friendly, reproducible, and adaptable segmentation tools to analyze complex cells, including those in the nervous system. A single tool enabling annotation-free instance segmentation of individual arborized *cells* spanning imaging modalities, species, cell types, and data sizes would increase speed, reproducibility, and ease of image analysis for neuroscience labs. Here we present ArborSeg, an open-source toolkit that addresses this need. Its default segmentation engine is a compact network trained entirely on synthetic image/label pairs from a purpose-built arbor simulator. This model is wrapped in a scalable pipeline that runs on larger-than-memory image volumes. Training on synthetic data alone keeps the model inexpensive to build and means no annotation of the training or test volumes is required, saving the user many hours of work. We benchmark it against fourteen external and classical baselines, all evaluated on eight hand-annotated 3D image volumes, including mouse astrocytes and neurons, human and zebrafish microglia, and iPSC-derived astrocytes in a neural organoid imaged with a diverse set of microscopy methods.

Finally, we also show our arbor simulator can train a detector that, with no real training labels or annotations, outperforms a detector trained on manually annotated real data in identifying cell somas in a dense brain benchmark dataset. This emphasizes the flexibility and potential of adapting synthetic data across multiple use cases. ArborSeg’s strong performance across a diverse set of samples and use cases showcases its utility for research applications in neuroscience and beyond.

## 2 Results

### 2.1 One model segments arborized cells across species, cell types and microscopes

To determine whether we could train a *generalizable* segmentation model using synthetic data, we assembled a collection of diverse test datasets spanning tissue from human, mouse, zebrafish, and neural organoids. These data were collected with multiple microscopy techniques, from simple epifluorescence to confocal and whole-brain light-sheet imaging. A single generalist ArborSeg model, trained only on synthetic data, segments every dataset of Figure 1a–e without any need for fine-tuning per dataset. By multiple metrics ArborSeg is the most accurate of the methods we benchmarked, including models trained on real annotated data (Sec. 2.3). ArborSeg segments across scales, straightforwardly handling simple confocal stacks (Figure 1 c,d,e), while also capable of detecting 28,823 microglia in a whole ∼5mm long cleared adult zebrafish brain (Figure 1a) and 216 microglia in a ∼1mm long larval zebrafish brain (Figure 1b). The same model segments human microglia in confocal stacks of the cortical layers of post-mortem donors (Figure 1c; 12 stacks from two donors, one example from each shown). In cases such as this, where partial cells may be contained within the imaged volume, a soma filter (Methods) separates cells whose soma lies in the section from the fragments of cells whose soma lies out of plane. Beyond microglia, the ArborSeg model is capable of segmenting many other arborized cell types such as a dense field of oligodendrocyte precursor cells and a retinal neuron with its long, thin processes intact (Figure 1d,e).

**Fig. 1.**
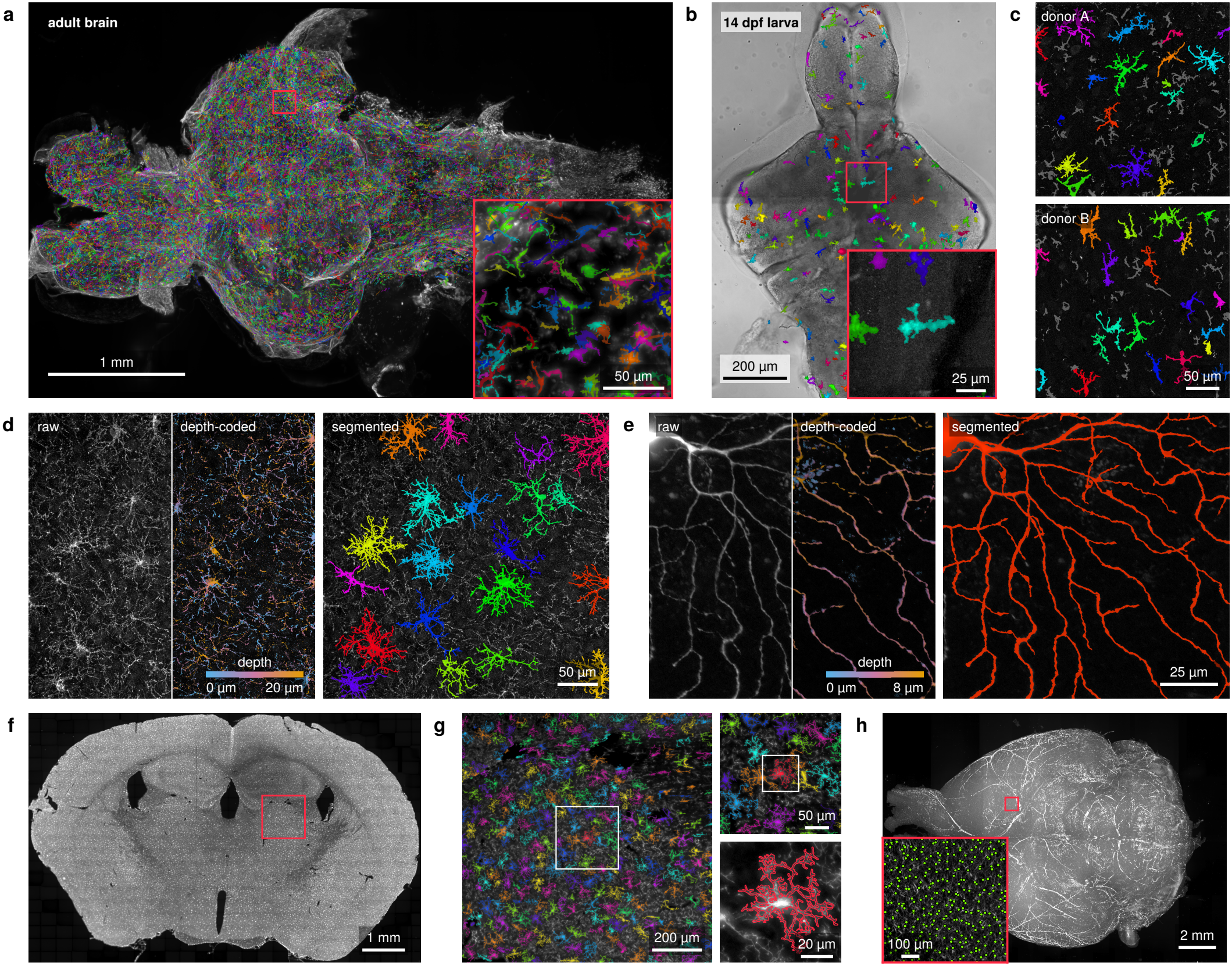
ArborSeg across species, cell types, and scales. All raw images are maximum-intensity projections of 3D volumes and all masks are 3D instances predicted by the ArborSeg model. **(a)** An adult zebrafish brain (light-sheet microscopy, 781 planes over 2mm in z, 0.33 TB uncompressed per channel) stained with 4C4 to label for microglia (grey) overlaid with 28,823 individually colored segmented microglia; anterior left, dorsally projected. Inset: the boxed 160 µm window at full resolution, projected over a 64-plane (160 µm) region of interest. **(b)** A 14 dpf Larval zebrafish brain (confocal, 81 planes over 200 µm): A transmitted light image overlaid with 216 individually colored segmented microglia. Inset: the boxed 124 µm window of the microglia channel at full resolution. **(c)** Human cortical microglia (layer 2/3) from two similarly aged donors with Alzheimer’s disease pathology (donors A and B; Supplementary Table 6). (confocal, 69 and 74 planes over 24 and 26 µm in z, and 291 *×* 291 µm in xy). Cells that pass the soma filter (Methods) are in color, the fragments of cells whose soma lies outside the section are in gray. **(d)** Oligodendrocyte precursor cells labeled by Matn4-eGFP (confocal, 147 planes over 38 µm in z) and **(e)** a dye-filled retinal ganglion cell from mouse retina (confocal, 64 planes over 13 µm in z): raw projection (left; its right half color-coded by depth, the color spanning the 5th–95th percentile of signal depth given on the bar) and segmented (right). **(f)** A Mouse coronal section (epifluorescence, 6.1 *×* 9.7 mm, 16 planes over 15 µm, 10,993 microglia) stained with IBA1; the box marks the 1 mm field represented in (g). **(g)** Zooms of (f): 1 mm field, 250 µm neighborhood, one cell (red); boxes mark the next zoom. **(h)** One whole adult mouse brain (CANVAS IBA1 light-sheet volume, 297 GB, 1,963 z planes over 7.9 mm, 4 *×* 1.8 *×* 1.8 µm ZYX voxels): dorsal projection of the IBA1 stained microglia channel; 2 mm bar. Inset: the boxed 690 µm window at full resolution (100 µm sub-slab) with a dot at each of the soma centers detected there, out of the 3,015,665 detected in the whole brain in 36 min on seven GPUs. All masks and detections come from models trained only on synthetic data from the ArborSeg simulator: the generalist model in (a–e) and, for the two IBA1 mouse datasets (f–h), the soma detection model of Figure 5f (with soma-seeded instances in (f,g)). In (d), small objects were filtered out, and in (e) the cell was cleaned up with the ArborSeg application’s editing tools (Methods). The quantitative read-outs of these datasets are reported in Figure 6.

We next adapted the synthetic data generator used to train ArborSeg to train a second model, extending ArborSeg to allow both segmentation and soma center detection in two mouse brain datasets stained with IBA1 to mark microglia: a coronal section and a whole brain from the publicly available CANVAS dataset^47^ (Figure 1f–h). In a 6.1 × 9.7mm mouse coronal section, 10,993 microglia were detected (Figure 1f–g), and 3,015,665 were detected in an entire mouse brain (Figure 1 h). This underscores that ArborSeg can produce a tremendous amount of data that would otherwise be too time-consuming or computationally challenging to produce. Together, these results show that ArborSeg is a generalist model that can segment arborized cells across species, cell type, cell label, imaging method and data size (Figure 1).

### 2.2 A simulator produces synthetic image volumes with exact labels for training in minutes

Training a segmentation model normally requires annotated examples where the target cell is carefully traced and discriminated from background or other structures. Producing this training data requires expert annotators and a considerable time investment. In contrast, we generate training data with a simulator. The training image/label pairs are produced with a geometric simulator that generates a random variety of arborized structures, renders these structures graphically, and uses domain randomization to simulate physical and optical properties of a microscopy image such as noise and point spread function (PSF) (Figure 2a). To create the training dataset for ArborSeg, we rendered 48 synthetic volumes. Each volume contains a cohort of procedurally grown arborized cells rendered through a sampled point-spread function, background noise, and the corresponding instance labels are known exactly (Figure 2a; Methods). Because the simulator samples its parameters at random, the 48 training volumes of the generalist model span a range of cell density, size, blur and signal-to-noise (Figure 2b).

**Fig. 2.**
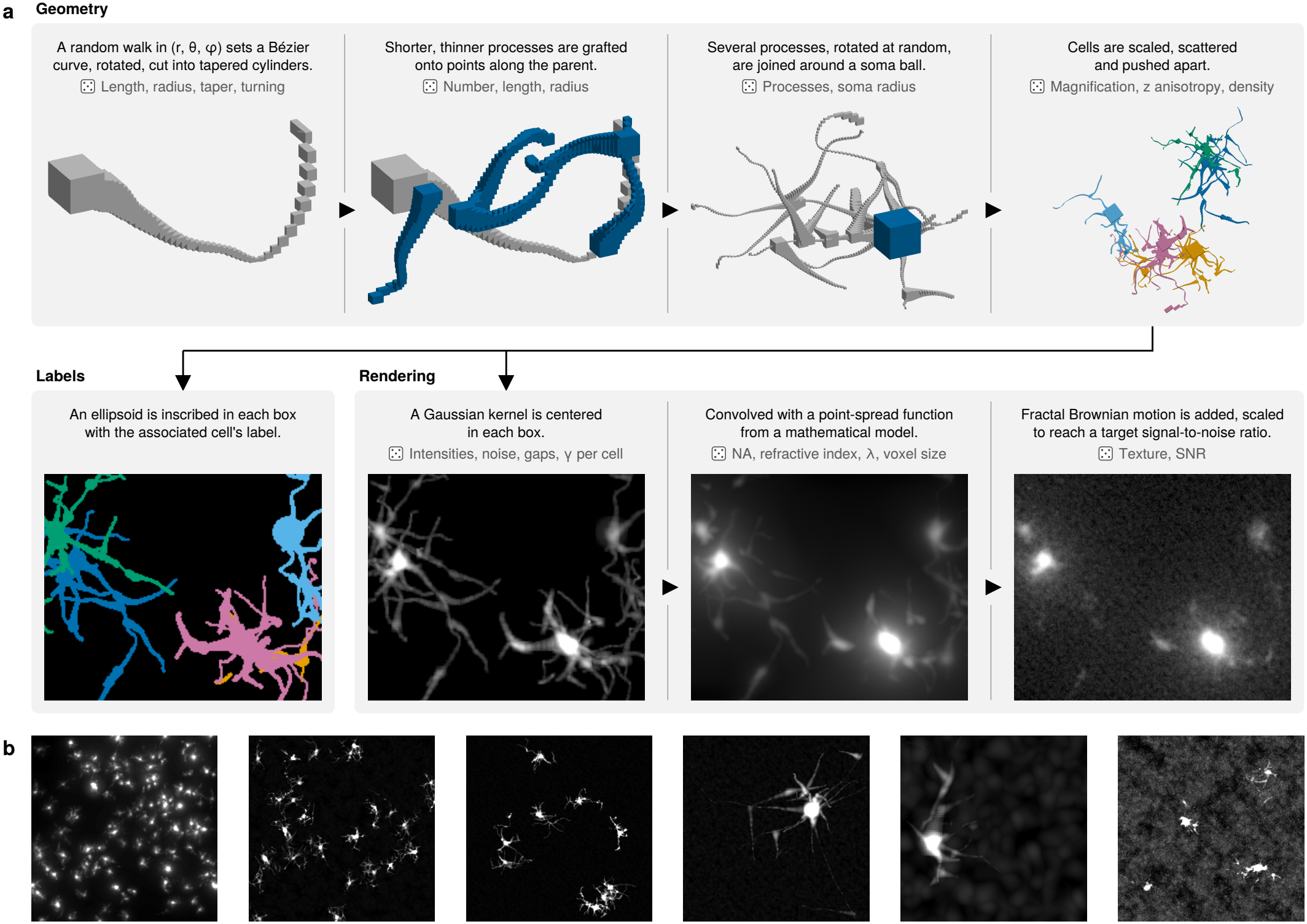
Synthetic data generation. **(a)** The simulator in three main stages: geometry construction, object labeling, and image rendering. Each card shows the actual output of its step. The quantities beside the die icon indicate that those are sampled at random at that stage (ranges in Methods). **(b)** Six of the 48 training volumes used to train the ArborSeg model, unmodified, showing the range of cell density, size, blur and signal-to-noise produced by the sampling. All image panels are *z* maximum projections of simulated volumes.

The resulting 48 volume dataset contains a total of 987 cell objects, with an average of 21 per volume (max. 150). Each volume measures *ZYX* = 96 × 384 × 384 voxels, and the average object occupies 2,300 voxels. Annotating these images by hand would take an estimated 96 hours, or twelve 8-hour days of dedicated work, by an expert carefully delineating cell boundaries in three dimensions (at the annotation rate we measured; Methods). Instead, our simulator generates these synthetic images with exact cell-mask labels in under 10 minutes using a CPU-based renderer written in Julia ^48^. To estimate how big of a dataset is needed to train our model, we conducted a sweep over 6 to 96 synthetic training volumes and two network widths. Performance on the annotated real volumes peaks at 48 volumes, and the wider network does not score higher, so neither more synthetic data drawn from this distribution nor more capacity by itself improves the model (Extended Data Fig. 1).

### 2.3 Trained only on synthetic data, ArborSeg outperforms methods trained on annotated real data

Synthetic data are only useful for our purposes if a model trained on them segments real cells at least as well as one trained on real expert-annotated data. To test the performance of a model trained on synthetic data against those trained on real data, we compared segmentation performance on eight hand-annotated volumes from three species, containing 417 cells imaged under different conditions (Figure 3a). Each method is trained in one of two ways (Figure 3b). In the *synthetic* arm it is trained on volumes and labels which both come from the simulator (Sec. 2.2), and is then evaluated on all eight test volumes. In the *annotated-real* arm it is trained on seven of the eight volumes and tested on the one held out, so that every volume is tested once (leave-one-out). We score each predicted cell by its volumetric overlap with the annotated cell (wSBD ^49^) and by the agreement of their skeletons, which tracks the thin processes (w-skel-SBD ^50^). Both scores run from 0 to 1, with 1 a perfect match (Methods).

**Fig. 3.**
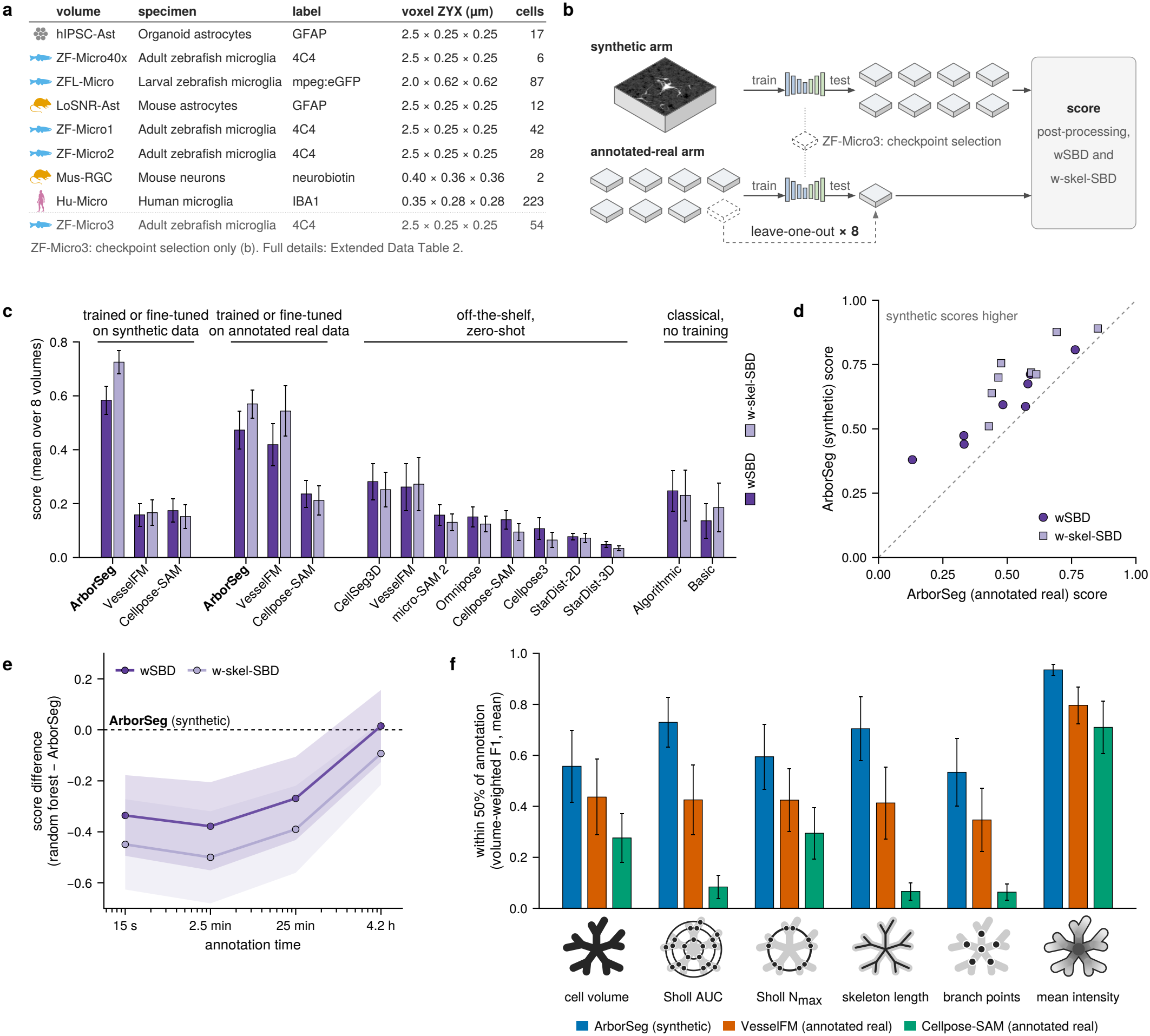
Benchmark performance and annotation cost. **(a)** The eight test volumes and the validation volume ZF-Micro3: species (icon), specimen, label, voxel size and number of annotated cells (full details in Extended Data Table 2). **(b)** Benchmark protocol. In the synthetic arm a method is trained once on synthetic data (as in Figure 5c) and tested on all eight test volumes of (a). In the annotated-real arm it is trained on seven annotated volumes and tested on the one held out, and this is repeated eight times so that every volume is held out once. The validation volume ZF-Micro3 is used only for checkpoint selection, in both arms. Methods that are not trained on these volumes are only tested. Every tested volume goes through the same instance post-processing (for methods that emit a foreground map) and is scored by wSBD and w-skel-SBD. **(c)** Weighted symmetric best-Dice (wSBD) and weighted skeleton SBD (w-skel-SBD) of every benchmarked method, shown as the mean *±* s.e.m. over the eight test volumes of Extended Data Table 2. Methods are grouped by the data they were trained or fine-tuned on, or as zero-shot and classical methods. VesselFM is scored after the same instance post-processing as ArborSeg, whereas the instance-native methods are scored on their own instances. A method that predicted no objects scores zero, and on the large-neuron Mus-RGC volume every method is evaluated at a common coarser pyramid level (Methods). The per-volume scores are given in Extended Data Fig. 2. **(d)** The same two scores as in (c) for ArborSeg trained on synthetic data (vertical axis) against ArborSeg trained on annotated real data in the leave-one-out protocol (horizontal axis), with one point per volume. Note that every point lies above the diagonal. **(e)** The annotation effort needed by the in-image random forest. The lines show its wSBD and w-skel-SBD minus those of the annotation-free ArborSeg model on the same volume, averaged over volumes, and the shading shows the s.d. across volumes. The hand-annotation budget is expressed as annotation time at 23,650 labeled voxels per hour (Methods). Above the dashed zero line the random forest scores higher. Per-volume curves are in Extended Data Fig. 4. **(f)** Recovery of six per-cell morphometrics by ArborSeg and the annotated-real arms of the two strongest fine-tuned baselines, VesselFM and Cellpose-SAM. A predicted cell counts as recovered only if it overlaps an annotated cell and its measurement lies within 50% of the annotated value. The score is the volume-weighted F1 of these matches, shown as the mean *±* s.e.m. over the eight volumes as in (c) (Methods). Each pictogram sketches its morphometric on a stylized cell.

Trained only on synthetic data, ArborSeg scores highest of the sixteen methods on both metrics (Figure 3c; per-volume scores in Extended Data Fig. 2). It outperforms every model trained or fine-tuned on annotated real data, achieving mean wSBD 0.58. The strongest external baseline, the annotated-real arm of the vessel-segmentation foundation model VesselFM ^46^, achieves a mean wSBD of 0.42, and the annotated-real arm of the generalist cell-segmentation model Cellpose-SAM ^28^ achieves 0.24. These scores fall well short of 1 partly because about a third of each annotated cell’s voxels lie on its edge, where a disagreement of a single voxel, in either the prediction or the manual annotation, lowers the score substantially. ArborSeg’s masks nonetheless preserve cell structure, recovering per-cell morphometrics for more of the tissue than either baseline (Section 2.5).

We compared the performance of the ArborSeg model trained on synthetic data against the same model trained on annotated real data. Synthetic training raises its mean wSBD by 23% (0.58 versus 0.47) and its mean w-skel-SBD by 27% (0.73 versus 0.57), and the synthetic arm scores higher on every one of the eight volumes, on both metrics (Figure 3d; two-sided exact sign test, *P* = 0.0078 on each metric, *n* = 8 volumes).

ArborSeg also ranks first on the unweighted, voxel-level and detection scores of Extended Data Table 1 and its volume-wide object counts stay within a factor of two of the annotation on seven of the eight volumes, where some other methods over- or under-count by an order of magnitude (Supplementary Table 3).

Methods not trained on our real or synthetic data score lower still. On w-skel-SBD, ArborSeg scores 2.7 × VesselFM and 8 × Cellpose-SAM used zero-shot, and about three and four times the two training-free classical baselines, a vesselness-filter pipeline (*Algorithmic*) and intensity thresholding (*Basic*; Methods). The other off-the-shelf cell-segmentation models, CellSeg3D ^51^, micro-SAM 2^52^, Omnipose ^31^, Cellpose3^53^, StarDist-2D ^29^ and StarDist-3D ^30^, follow the same trend. The best of them, CellSeg3D, ranks above the annotated-real arm of Cellpose-SAM, although its instance parameters are tuned against each test volume’s own ground truth (Supplementary Table 5).

The masks behind these scores show where the gap comes from (Figure 4). ArborSeg recovers the main arbor of the isolated Mus-RGC neuron and of the Hu-Micro and ZF-Micro40x microglia, tracing the fine processes out toward their tips where the reference does, whereas the baselines reduce arbors to blobs, fragment their distal processes, or return nothing. Some models fall short even when their settings are tuned per volume against the ground truth (Extended Data Fig. 3 and Supplementary Table 5). We emphasize that the gap in performance we show for these popular models lies in the domain tested, and they show exceptional performance in other domains that better match their training data.

**Fig. 4.**
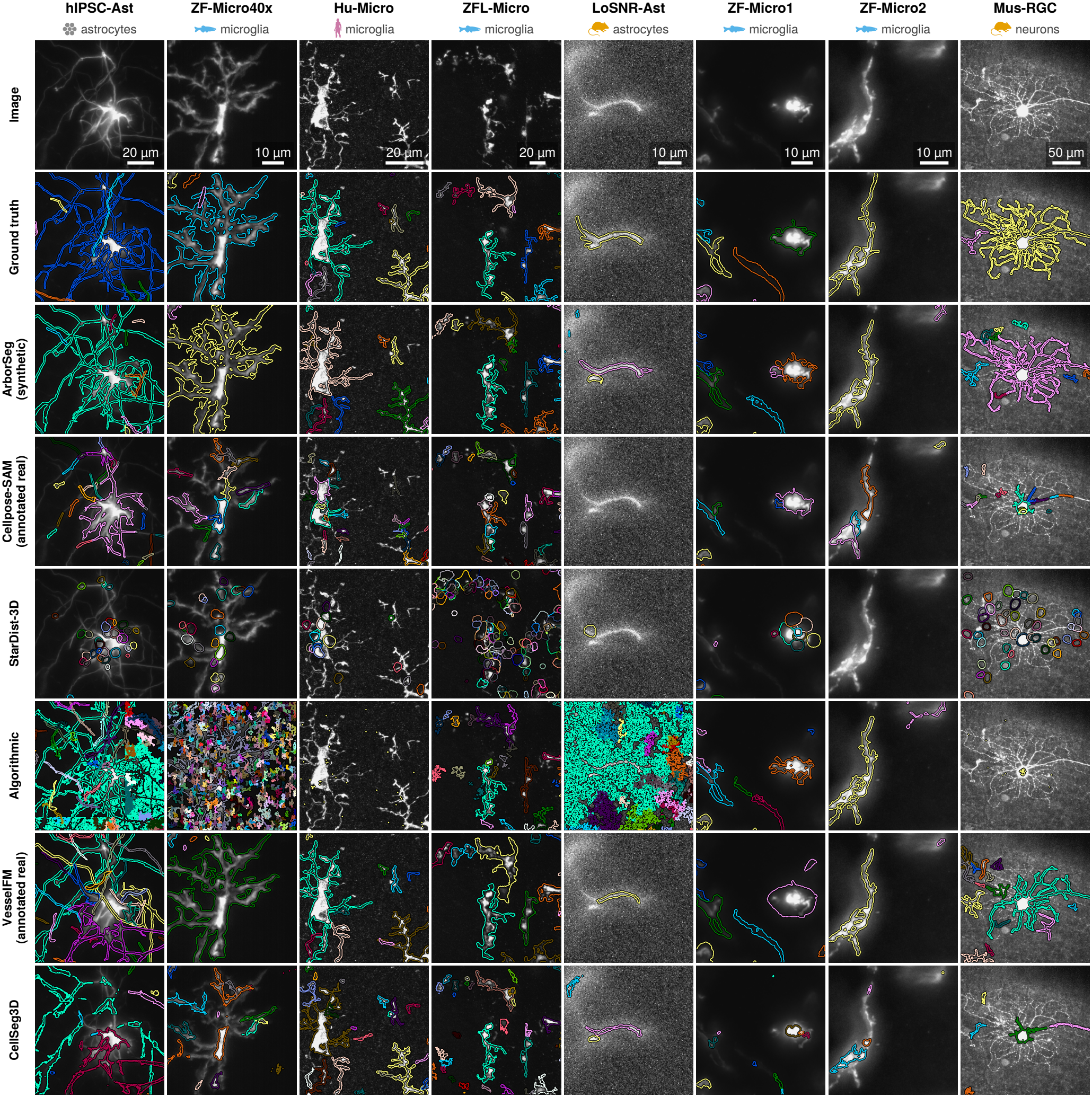
Qualitative segmentation comparison. Each column is a Z max-intensity projection of a region of interest from individual test volumes of our 8 diverse datasets (Extended Data Table 2), chosen manually for legibility and centered on a representative large cell. For ZFL-Micro it is centered on a small cluster instead. ZF-Micro3 is excluded, as it is only used to select checkpoints (Figure 3b). We selected a sub-range from the entire z-stack for denser samples such as ZFL-Micro, LoSNR-Ast, ZF-Micro1 and ZF-Micro2 so cells above and below the one shown do not overlay it. Every column uses the same xy dimensions. Each column header gives the volume’s species (icon, as in Figure 3a) and cell type. Each panel overlays per-object outlines on the same grayscale image, with color distinguishing instances within a panel only. On Mus-RGC, instances are shown at the common coarser pyramid level used in the benchmark of Figure 3c (Methods).

### 2.4 Matching ArborSeg takes hours of annotation per volume

Annotation is often accomplished with *machine-assistance* in the form of lightweight, in-image classifiers such as ilastik ^54^ and Trainable Weka Segmentation ^55^. We quantify how much manual effort using this approach would be needed to match the performance of ArborSeg’s annotation-free synthetic model. We use a scriptable random forest classifier trained on each test volume with a variable annotation budget (Methods). Figure 3e shows its scores relative to ArborSeg as a function of this budget. The random forest reaches ArborSeg on volumetric overlap (wSBD) only in the largest budget we ran, corresponding to several hours of annotation effort per volume, and on the skeleton metric (w-skel-SBD) it is not matched at any budget. The spread across volumes is large (Figure 3e, shading; Extended Data Fig. 4), in particular some are “easier” for the random forest than others, ZF-Micro40x most of all, where it scores highest of any volume and overtakes ArborSeg. The broad picture is nevertheless that a classifier trained in a bespoke fashion for each volume matches ArborSeg only after substantial manual effort, and that effort recurs for every new volume.

### 2.5 ArborSeg recovers per-cell morphology

Segmentation is typically a first step toward measuring individual cells, such as their size, arbor length or branching complexity. We therefore asked whether each method’s masks yield accurate per-cell morphometrics. For every predicted cell that overlaps an annotated one, we compare six measurements (volume, Sholl AUC and *N*_max_, skeleton length, branch points and mean intensity) between the prediction and the annotation, and count the measurement as recovered if it lies within 50% of the annotated value (Methods). We summarize this as a volume-weighted F1 score, which can be read as the fraction of segmented tissue that yields a usable per-cell measurement, and compare ArborSeg against the annotated-real arms of the two strongest baselines, VesselFM and Cellpose-SAM (Figure 3f). ArborSeg recovers more of the tissue than either baseline on every morphometric, with the largest margins on Sholl AUC and skeleton length (volume-weighted F1 of 0.73 and 0.70, mean over volumes). For every morphometric other than intensity, the two baselines recover at most about half of the tissue they detect, and the fragmented arbors of Cellpose-SAM yield usable Sholl AUC, skeleton length and branch-point measurements for less than a tenth of the tissue. Results at other error tolerances are shown in Extended Data Fig. 5.

### 2.6 A pipeline that scales to larger-than-memory volumes

Whole-brain volumetric images are very large and cannot be loaded and processed in main memory as a single entity. For example, the size of a zebrafish brain imaged with light-sheet microscopy at ∼26× magnification can be *ZYX* = 781 × 18,581 × 11,433 voxels (about 2 × 4.7 × 2.9 mm) in each of three channels, requiring about 1 TB of storage, and a mouse brain at the same resolution can be *ZYX* = 4,000 × 55,000 × 32,000 voxels (about 10 × 13.9 × 8.1 mm) and require about 14 TB of storage per channel. To enable end-to-end analysis of whole brains, we implemented a pipeline for handling very large volumes in an efficient manner (Figure 5a). It first stitches microscope tiles into one chunked volume in OME-Zarr format ^56^, from which windows (sub-volumes) are loaded only when needed. It then segments overlapping windows in parallel using one GPU worker per window, joins the pieces of each cell across neighboring windows so that the cell receives a single label, merges the windows into a full-resolution labeled volume, and, if an atlas is available, registers it so that every cell carries a region before computing per-cell morphometrics (Methods). The images, segmentation masks and per-cell metrics can then be browsed in a built-in viewer based on napari ^57^.

**Fig. 5.**
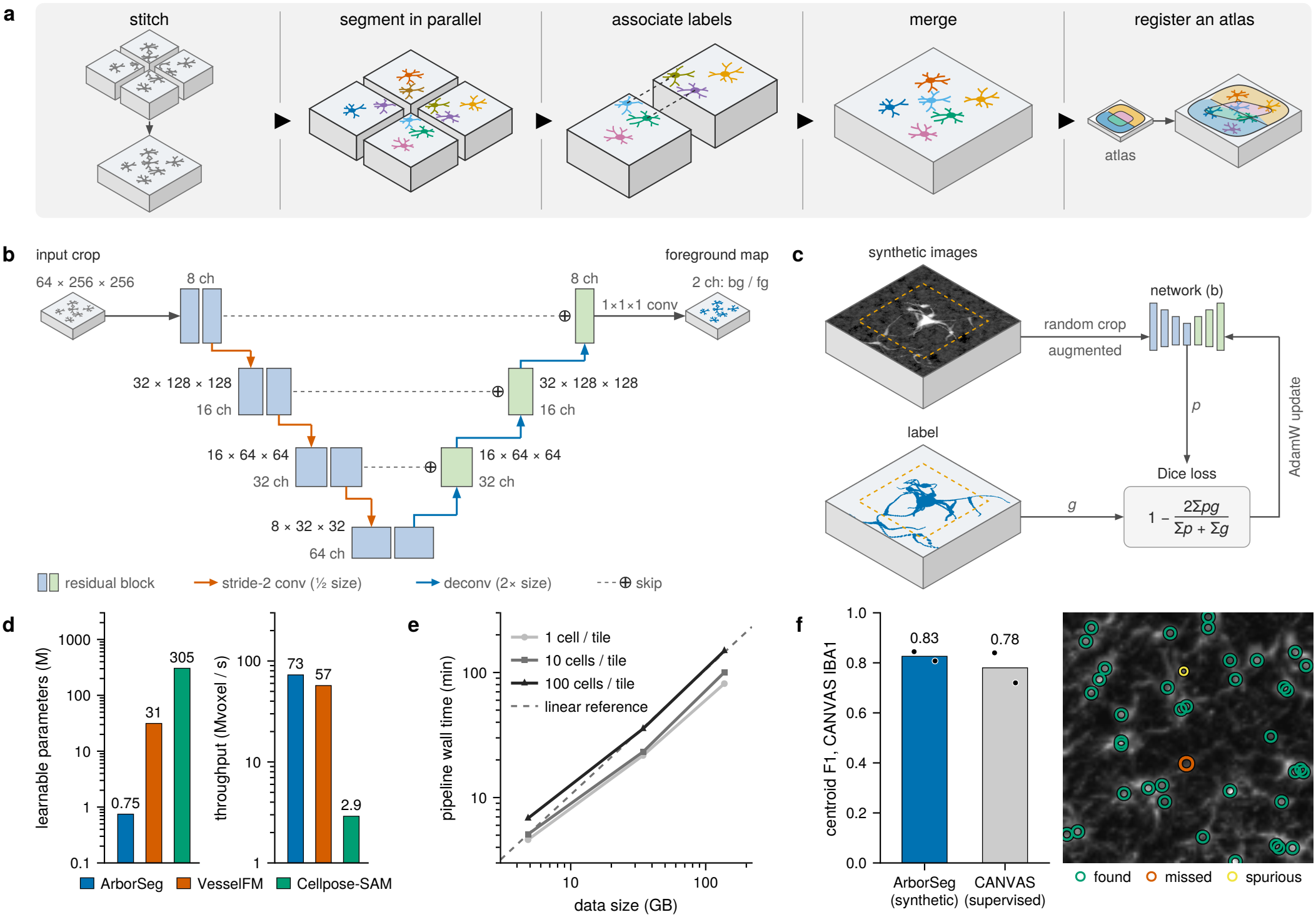
Pipeline, network, cost and detection. **(a)** The ArborSeg pipeline in five stages. Microscope tiles are stitched into one lazily chunked volume; the volume is cut into overlapping windows that are segmented in parallel, one GPU worker with any segmenter per window. Objects seen by two neighboring windows are associated through their overlap so that each cell receives one label; the windows are merged into a full-resolution instance volume; and, if requested, a reference atlas is deformably registered to the specimen so that every cell is associated to a region. Per-object morphometrics and per-region summaries follow (Methods). **(b)** The segmentation network, a 3D SegResNet. Each slab is one residual block (group normalization, ReLU and two 3 *×* 3 *×* 3 convolutions with an identity shortcut), two per encoder level and one per decoder level. Each level, encoder and decoder, is labeled with its spatial size for a 64 *×* 256 *×* 256 crop and its number of channels. A final 1 *×* 1 *×* 1 convolution gives background and foreground such that the network has 747,602 learnable parameters in total. **(c)** Training. A random, augmented crop of a synthetic image (dashed square) is passed through the network, and the predicted foreground probability *p* is compared with the foreground *g* of the simulator’s exact label by the Dice loss, whose gradient updates the weights (AdamW). Shown are maximum projections of one of the 48 training volumes of the generalist model (Figure 2) and of its foreground. The generalist model was trained once, in 53 min on eight GPUs, and selected by wSBD on ZF-Micro3 (Methods). **(d)** Size and speed of the three networks trained in both the annotated-real and synthetic arms. The left chart gives their learnable parameters and the right their raw throughput, measured from one forward pass on each network’s native inference patch at batch size 1 on a single A100 (Methods). **(e)** Wall time of the full pipeline against data size on an eight-GPU server at three cell densities, with a linear reference, on logarithmic axes. Each point is one run (Extended Data Fig. 6). **(f)** Label-free detection on the CANVAS IBA1 benchmark. The bars give the centroid-F1, averaged over the two reported regions, of our synthetic-trained center-heatmap detector and of the CANVAS detector, which was trained on manually annotated real data. The dots give each region separately, 0.84 and 0.81 for ours against 0.84 and 0.72 for the CANVAS detector. The image is a slab maximum projection of part of region 2, in which every annotated soma is ringed by whether the detector found it (green) or missed it (vermilion) and every spurious detection is ringed in yellow, matched within five voxels (Methods). Both regions are shown in Extended Data Fig. 7d.

With this divide-and-conquer design, the ArborSeg pipeline streams larger-than-memory volumes at a near-constant rate per gigabyte. An eight-GPU server processes 50 to 100 GB of data per hour depending on cell density (Figure 5e), and we estimate 35 to 50 GB per hour on a single GPU (Methods). Segmentation inference scales linearly with the number of GPUs (Extended Data Fig. 6d). Using this same pipeline, we processed stacks of 0.07 to 4 GB from human cortex, mouse cortex and retina, and larval zebrafish (Figure 1b–e), and the 1 TB adult zebrafish brain of Figure 1a. We evaluated processing speed by emulating a machine profile with limited resources with only 16 GB of RAM and a single 4 GB GPU. Under these conditions, processing a 34 GB volume cannot be completed in main memory, yet the ArborSeg pipeline completes the job in about an hour, at the same rate of about 30 GB per hour as for smaller volumes that fit in memory (Extended Data Fig. 6f).

### 2.7 A compact network that trains in under an hour and runs faster than larger models

ArborSeg is designed to be a lightweight generalist model that can be run efficiently on large-scale data (e.g., many large volumes). While the synthetic training dataset includes highly diverse images that reflect a large space of experimental variations, the target image modality (3D, gray scale) and the type of objects (arborized cells) remain specific. For this reason, we hypothesized that a small model could learn to separate foreground from background accurately, saving computation time without sacrificing performance. Therefore, the ArborSeg segmentation network is a small stock model: a 3D SegResNet ^58^ implemented in the MONAI framework ^59^ (Figure 5b). This network is trained on 64 × 256 × 256 crops and applied to test image volumes by sliding window. As a result, our convolutional network has less than one million total learnable parameters; with 747,602 parameters, the ArborSeg segmentation network is about forty times smaller than VesselFM ^46^ and four hundred times smaller than Cellpose-SAM ^28^. This makes ArborSeg fast both at training and testing time.

Our compact network architecture can be trained on the set of 48 synthetic volumes in 53 min using eight NVIDIA RTX A6000 GPUs (Figure 5c). Minibatches of 64 crops of size 64 × 256 × 256 are randomly sampled and augmented to train this network (Methods). Intuitively, the training objective is to minimize overlap errors between ground truth masks and predicted masks using the Dice loss, which is optimized using AdamW ^60^ for at most 50 epochs. At test time, the ArborSeg network is the fastest, able to process 73 million voxels per second, compared to 57 million by VesselFM, and only 2.9 million by Cellpose-SAM (Figure 5d). Altogether, these results show that ArborSeg is a compact and ultra-fast model designed to enable efficient, whole-brain, volumetric image analysis.

### 2.8 ArborSeg’s Simulator can be re-tuned for other segmentation tasks

The ArborSeg generalist model is a foreground/background semantic segmenter. A natural extension of this type of model is to enable the model to output a heatmap reporting the locations of cell soma. This helps in dense images, where touching cells merge in the foreground mask, because each detected soma can then seed the division of that mask into individual cells. Soma detection is also informative on its own since positions alone still give cell counts and densities, as for the whole mouse brain of Figure 6g,h. A public benchmark for this task is CANVAS ^47^, which consists of six cleared mouse brains, one per cell-type marker, imaged by light-sheet microscopy at 1.8 × 1.8 × 4 µm (*x*, *y*, *z*). Cell centers are annotated in six regions per brain, three of which are publicly released. For microglia (IBA1), each released region is 720 × 720 × 800 µm and holds about 2,000 cells, annotated entirely by hand. We trained a soma detector for these data on synthetic volumes alone, generated by the same simulator with only its parameters changed (Supplementary Table 1). We use one of the three released regions to both calibrate the simulator and select the final model checkpoint and peak-finding thresholds, then test on the other two as held-out regions. We use the same SegResNet architecture from the generalist model with an added center-heatmap output channel (Extended Data Fig. 7a) and generate 48 new synthetic images (Extended Data Fig. 7b) with both foreground labels and soma labels for training.

**Fig. 6.**
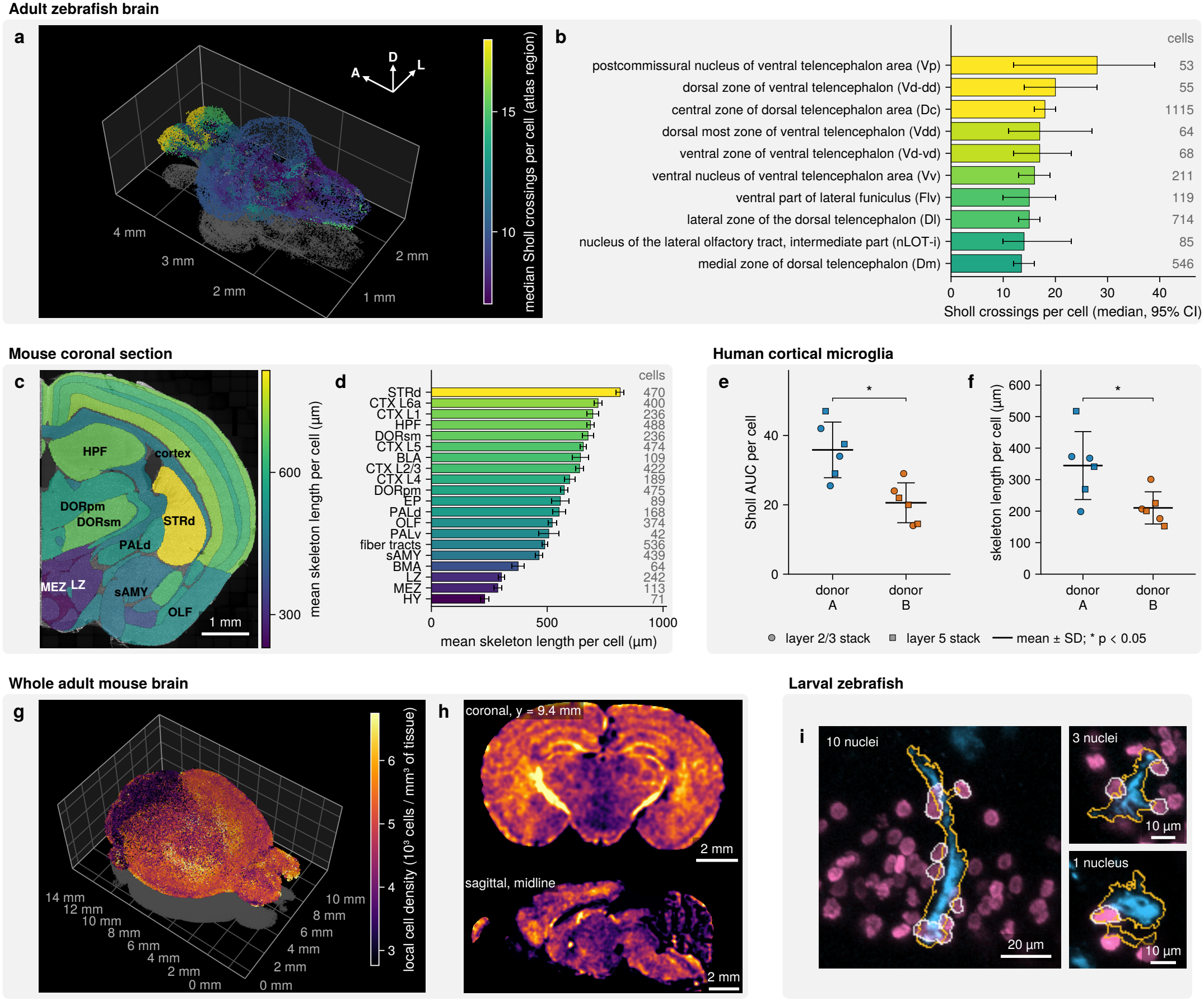
Quantitative biology from segmentations. The panels are grouped by the datasets of Figure 1. *Adult zebrafish brain* (Figure 1a).**(a)** The 28,823 cells in 3D, each colored by the median Sholl AUC of its atlas region. Regions with fewer than 30 cells are gray, and the axes mark anterior (A), left (L) and dorsal (D). **(b)** Sholl crossings per cell for the ten most ramified of the 84 atlas regions with at least 50 cells, shown as the median and its 95% confidence interval over the cells of each region, with the cell count. Cranial nerves, nerve roots and the atlas’s unassigned regions are not ranked. Colors are as in (a). *Mouse coronal section* (Figure 1f,g). **(c)** Allen CCF regions of the right hemisphere colored by the mean skeleton length per cell, measured on the 2D skeleton of each cell’s maximum projection (Methods). The map covers the 5,637 soma-bearing microglia in the 20 regions with at least 40 cells, out of 5,772 in the hemisphere. **(d)** The same metric for every region, shown as the mean *±* s.e.m. over its cells with the cell count. Because the slab is only 16 µm thick, these skeleton lengths are lower bounds, but they are comparable between regions of one section. *Human cortical microglia (*Figure 1c). **(e)** Per-cell Sholl AUC and **(f)** skeleton length for donors A and B of Figure 1c (similarly aged, both with Alzheimer’s disease pathology; A cognitively resilient, B not). Each point is one stack and gives the median over its cells; each donor has six stacks, circles for layer 2/3 and squares for layer 5. The black lines show the mean *±* s.d., and the two donors are compared on stacks by a two-sided Mann–Whitney U test. *Whole adult mouse brain (*Figure 1h). All 3,015,665 soma centers detected inside the tissue are binned at 100 µm and expressed per mm^3^ of tissue, with each bin’s tissue volume taken from the brain mask (Methods). **(g)** A random 400,000 of the centers in 3D, colored by the local density after smoothing the bins by one bin. **(h)** A 300 µm coronal and a sagittal slab of the local density at 30 µm pixels, Gaussian-smoothed with *σ* = 75 µm. The color scale is as in (g), and black is outside the tissue. *Larval zebrafish (*Figure 1b). **(i)** Contacts between microglia and pH3^+^ nuclei, where contact means lying within 1.24 µm (Methods): three microglia shown with every nucleus they touch (ten, three and one), projected over the planes they occupy. The microglia channel is cyan and the pH3^+^ channel pink, and touched nuclei are highlighted with a white border. The generalist model produced the segmentations in (a,b), (e,f) and (i), and the center-heatmap network produced the soma-seeded instances in (c,d) and the detections in (g,h). No annotation of either mouse dataset is used for training.

On the two held-out regions, the detector reaches a mean centroid-F1 (how well predicted cell centers match the annotated ones) of 0.83, against 0.78 for the ConvMixer detector that the original CANVAS study trained on manually annotated real data (Figure 5f), and scores above the generalist model, whose centroids are read off its segmentation (Extended Data Fig. 7). Because CANVAS’s own test split is not publicly released, both reported regions fall in the CANVAS detector’s training split. That is less of an advantage to it than it appears, since the same model scores higher on the unreleased split (0.85) than on the two reported regions, so the comparison is against its weaker split. The detector, not the generalist model, is also the network behind the two mouse datasets of Figure 1f–h.

### 2.9 ArborSeg enables study of individual cells from sections to whole brains

The instance segmentations produced by ArborSeg allow flexible downstream analysis in a variety of ways, but for ease-of-use, the ArborSeg pipeline also produces a table of per-cell morphological measurements of common metrics like volume, Sholl, and skeleton length. To illustrate the versatility of the segmentation and measurements produced by ArborSeg, we show a variety of applications in Figure 6 produced from the datasets in Figure 1. It should be noted that each example comes from one or two specimens and therefore should not be interpreted as biological findings.

Study of regional differences between cells was an initial motivation for the development of ArborSeg. We show the cleared adult zebrafish brain depicted in Figure 1a registered to the adult zebrafish brain atlas ^61^ and reduced to a per-cell table in a single run, yielding 28,823 microglia across 165 atlas regions, each with a volume, Sholl profile and per-channel intensity (Figure 1a). In the adult zebrafish brain, microglia density varies by more than an order of magnitude between regions (1.5 to 24 × 10^3^ cells mm*^−^*^3^ over the regions with at least 30 cells). For this sample, nine of the ten regions with the most ramified microglia, by median Sholl AUC over the 84 regions with at least 50 cells, lie in the telencephalon (Figure 6a,b).

A similar analysis can be done on brain slice data. A 6.1 × 9.7 mm mouse coronal section yields 10,993 microglia, each a soma with its arbor (Figure 1f,g). This was segmented with the detector network of Sec. 2.8 (Methods) rather than the generalist model because it is better suited to denser fields of cells. In the coronal section, after registration to the Allen CCF ^62^ the mean skeleton length per cell is read off region by region (Figure 6c,d). For this individual sample, the largest microglial arbors were in the dorsal striatum, followed by the cortical layers, hippocampus, thalamus and basolateral amygdala. The smallest arbors were in the hypothalamus, a three-fold range against standard errors of a few percent.

To provide an example of how ArborSeg can be used to measure differences between biological samples, we next used ArborSeg to compare microglial morphology in tissue from two human donors (Figure 1c). These samples are cortical tissue slices from similarly aged donors with Alzheimer’s disease pathology (Supplementary Table 6). Despite both having amyloid plaque and neurofibrillary tangles present, one donor (A) had normal cognitive status, while the other donor (B) had dementia. To understand how microglia may play a role in cognitive resilience, comparisons can be made between such samples to look at morphology changes. Indeed, these two donors show differences in microglial morphology (Figure 6e,f). With one donor per group and six stacks per donor, spanning cortical layers 2/3 and 5, the median microglia of donor B have a smaller Sholl AUC than those of cognitively resilient donor A (20.6 *±* 5.8 against 35.8 *±* 8.0; two-sided Mann–Whitney *p* = 0.010) and a shorter skeleton (210 *±* 51 against 345 *±* 108 µm; *p* = 0.041).

ArborSeg analysis can scale up as required - the same detector described in section 2.8 processed one whole adult mouse brain labeled with IBA1 (from the CANVAS dataset), a 297 GB volume, end to end in 36 min on seven GPUs, yielding 3,015,665 microglia soma centers (Figure 1h). The soma centers detected across the whole mouse brain can be displayed as a microglia density map (Figure 6g,h). Their mean density, 4.5 × 10^3^ cells mm*^−^*^3^, is close to the 4.6–4.9 × 10^3^ of the three regions of this brain annotated by the CANVAS authors, and inside those regions the whole-brain run detects cells at least as accurately as when each region is cropped out and processed alone (Methods), plausibly because the network now sees context beyond each region’s box. Along the anterior–posterior axis the density of 100 µm regions of interest stays between 3.3 and 5.8 × 10^3^ cells mm*^−^*^3^ of tissue, and is highest in the fore and mid-brain areas including the cortex and olfactory bulbs, while it remains lower in the cerebellum (Figure 6h). Locally (Figure 6g,h) the density field resolves the layered structure of cortex and hippocampus.

Finally, because ArborSeg outputs a full 3D mask for each cell, it can detect interactions between different cell types and structures within the brain. To demonstrate, we used a 14 dpf larval zebrafish brain co-labeled for proliferating cell nuclei (phospho-histone H3, pH3) and microglia (*mpeg1:eGFP* transgenic line)(Figure 1b). Intersecting the microglia labels with pH3^+^ nuclei segmented from a second channel identifies the microglia in contact with a proliferating cell. In this larval brain, 23 of the 216 microglia touch a pH3^+^ nucleus, together touching 48 of the 1,190 nuclei. One microglial cell can contact several dividing cells at once, up to ten for one cell lying along a proliferative zone (Figure 6i). This type of analysis can be adapted to nearly any two labels to study glia-glia or glia-neuron interactions, measure co-localizing labels, or distribution of cells with respect to other segmented structures. Together, these results strongly support the power and versatility of ArborSeg for neurobiological studies of arborized cells.

## 3 Discussion

The large data sizes associated with light-sheet microscopy and cleared tissue imaging necessitate automated analysis, but there exist limited tools that can measure both very large data and complex arborized cells. Here we demonstrate that generation of 3D synthetic arborized data coupled with domain randomization effectively trains a compact generalist model for arborized cell segmentation (ArborSeg), avoiding the training data bottleneck usually associated with deep learning models. This, in turn, saves many hours of user annotation time (Figure 3e). We demonstrate that ArborSeg can segment complex, arborized cells like neurons and glia across multi-terabyte data from different microscopes and species. This allows a user to go from a whole cleared brain volume to per-cell morphological data aligned to a brain atlas with no hand-annotation (Figure 6a,c,g). We also show that the same synthetic data generator can extend ArborSeg to soma detection. This demonstrates that the synthetic data generator can be re-tuned to match a variety of use cases with less user-investment than preparing, acquiring, and hand-annotating real data. ArborSeg can be flexibly applied across diverse types of data, as demonstrated (Figure 1 and 6). ArborSeg achieves the highest mean volumetric and skeleton scores of every method we benchmarked on our eight annotated test volumes, including ArborSeg trained on annotated real data (Figure 3c,d).

The strong performance of ArborSeg most likely results from our image generation strategy rather than from synthetic data itself. The labels associated with the synthetic data are exact out to the thinnest process, so the resulting network is trained on the full distal arbor that the per-cell morphometrics depend on (Figure 3f). This contrasts to human annotated data, where small pixel-level errors are easy to make on long fine processes, as well as to existing models, which fail in ways that are predictable by their learned expectations (Figure 4). For example, StarDist-3D’s star-convex polyhedra cannot represent an arbor ^30^, Cellpose-SAM and VesselFM fragment or thicken the thin distal processes, and the self-supervised CellSeg3D checkpoint was fitted to another domain ^51^. Use of synthetic data alone, however, is not sufficient for improved performance in all applications since fine-tuning VesselFM and Cellpose-SAM on our synthetic volumes was worse than fine-tuning them on annotated real data (Figure 3c). This difference may reflect that these are pretrained models, or that neither synthetic arm was tuned for its host architecture. The contexts in which synthetic data outperforms real data is a rich question for future exploration.

Though we attempted as broad a test set as possible, some domains remain uncovered. All of the test and validation data is fluorescence-based, and two cell types segmented - oligodendrocyte precursor cells (Figure 1d), and mouse microglia (Figure 1f,g), have no user-annotated ground truth to test accuracy. Some volumes also hold few cells, e.g. the mouse volume has two annotated neurons and three others fewer than twenty, so their weighted scores turn on a handful of objects. The ground truth annotations are themselves noisy; each was checked by eye and original annotation were contributed by experts, but we did not estimate annotator error. Because every method is scored against the same labels and the margins in Figure 3c are large, this noise is unlikely to change the ranking.

The generalist model also has clear failure modes, primarily merging of touching cells. Glia are often sufficiently tiled that this is not a problem, but on dense IBA1-labeled mouse brain sections (Figure 1f,g,h) the generalist model recovers most but not all of the arbor found by the detector. Thus for dense fields such as that sample and the whole mouse brain, the detector model was used. ArborSeg can also fail for very large cells, which can fragment at full resolution. Therefore the mouse RGC neuron and the human microglia analyzed in Figures 1c and 6e,f, were segmented at lower resolution. Each of these failures makes sense when considering the simulator renders sparse, single-marker cells with a soma and tapered processes. Specimens that diverge from that type of data can be addressed by simply retuning the simulator and training a new model on the simulator’s output. Because the simulator already emits exact instance and soma labels, instance-aware outputs such as the detector’s center heatmap can be trained without annotation, and combining that readout with the generalist model’s broad randomization is a direct route to separating touching cells. To facilitate training of additional models for dealing with arborized cells, we will publicly release our instance-annotated volumes upon publication as a step towards a benchmark for the field.

ArborSeg, its simulator and the generalist model will be publicly released as open source upon publication. Our results suggest that, for arborized cells, effort spent modeling and simulating data can return more than effort spent annotating it. As tissue-clearing pipelines push towards more diverse sample types and whole organisms, a simulator that can be retargeted to a new specimen with little or no annotation may provide a greater payoff than large-scale annotation campaigns. We believe that our results serve as a foundation for further exploration of synthetic data in model training.

## 4 Methods

ArborSeg comprises two complementary parts: (1) a scalable analysis pipeline that runs any instance-segmentation algorithm on larger-than-memory data, and (2) a deep-learning model (the default segmentation engine of the pipeline) trained entirely on synthetic data. We describe the pipeline first, then the simulator, the annotated real volumes, and model training.

### 4.1 Core Tool

To scale to large datasets, all ingested images are first converted to the OME-Zarr ^56^ file format for lazy access to arbitrary chunks. During the storage process, a pyramid of XY (optionally, Z) downsampled resolutions is constructed for use in downstream tasks, with the number of levels chosen so that the coarsest level is small enough to fit in memory for GPU-bound downstream steps. Any required stitching is accomplished using multiview-stitcher ^63^, which can efficiently load data across raw images with memory maps; PetaKit5D is a comparable Zarr-based toolkit for petabyte-scale light-sheet data ^64^.

To run an instance segmentation algorithm on larger-than-memory data, we first construct an overlapping tiling on the full image. The size and number of tiles are adjustable parameters to ensure adaptability on machines with varying degrees of compute. The desired instance segmentation algorithm is then run on each tile sequentially, or distributed across multiple GPUs if available. To further reduce computational overhead, segmentation may optionally be run on a coarser level of the image pyramid, with the resulting labels upsampled back to full resolution. After each tile is processed, it is saved to disk as an intermediate Zarr file; these are significantly smaller than the original images due to the sparsity of labels. Each tile is associated with the total number of identified objects. Then, to ensure that each tile has a unique set of labels, we execute one full pass over each tile to relabel its objects sequentially, maintaining a running count of the total number of objects seen so far. Next, we consolidate labels across overlapping tiles. For each tile, we check each of its neighbors for object labels whose pixel-level overlap with objects in the active tile is at least a fixed number of shared voxels. This can be computed efficiently by reducing tile-neighbor pairs to linear indices. Each such overlap is added as an edge on a graph whose nodes are object labels across the entire image. After checking each tile, we compute the connected components of this graph and merge all labels within each component into a single object, applying the resulting label mapping to each tile with one more full pass. Note that this merge is transitive: if object *A* overlaps *B* and *B* overlaps *C*, all three are merged even when *A* and *C* are disjoint. The tiling is constructed in *Y* and *X* only; each window spans the full depth of the volume, so decomposition is in-plane. Finally, the segmentation tiles are concatenated using Dask ^65^ and written to the OME-Zarr store holding the original image with the same downsampling factors. Overlapping regions are reduced by computing the maximum across labels. For object pairs that were merged this has no effect. For pairs whose overlap fell below the association threshold, the higher identifier wins within the overlap band.

If atlas registration is requested, ArborSeg warps a reference brain atlas (e.g., the Adult Zebrafish Brain Atlas ^61^), accessed through the BrainGlobe Atlas API ^66^, onto the image using FireANTs ^67^, a GPU-accelerated diffeomorphic registration framework in the lineage of ANTs ^68^. Because the cell marker is sparse while the atlas template is dense, all stages use mutual information. A moments-based initialization aligns the centers of mass and principal axes, followed by an affine and then a deformable (greedy) warp. Registration is performed on an isotropic grid that spans the imaged field of view at the atlas’s voxel spacing, rather than on the raw image, so GPU memory depends on the physical extent of the sample and not on the acquisition resolution. If memory is still exceeded, the grid is automatically coarsened and the registration retried. The warped atlas annotation is stored at an image pyramid level, from which each object is later assigned to its brain region.

Next, in a stage we call the census, we compute the bounding box of each object. This is again done directly on the largest downsample of the data that fits into memory. Where that limit is reached, nearest-neighbor downsampling of the label volume can destroy objects only a few voxels across; these are typically considered noise and are undesirable for downstream applications. The resulting bounding boxes are then rescaled to the full size image using the known downsample factors. During this stage, if the atlas registration exists we can also assign to each object the brain region to which it belongs using the same algorithm that computed label associations between neighboring tiles during segmentation.

Finally, we compute per-object statistics on the segmentation masks with scikit-image ^69^. These include classical region properties such as volume and the Euler characteristic, and the per-channel signal intensity within each mask for co-localization analysis across imaging channels. Each object also receives a Sholl analysis ^70^. Its skeleton is computed by three-dimensional thinning of a crop around the object, and Skan ^71^ counts where the skeleton crosses shells spaced every 5 µm. We summarize each profile by the Sholl AUC (the total crossings over all shells) and the peak crossing count *N*_max_. Objects whose bounding box falls outside a configurable size range, or whose in-mask signal-to-noise falls below a configurable floor, are dropped from the population at this stage. All statistics are computed at native resolution using the known bounding boxes, which enables straightforward parallelization and avoids loading the full image. The images, segmentation masks, and per-object metrics can be browsed in a built-in viewer based on napari ^57^.

### 4.2 Synthetic Data

The pipeline described above is agnostic to the segmentation algorithm it runs. ArborSeg’s generalist model is a deep network trained exclusively on synthetic data and evaluated exclusively on real data. The only real volume touched during training is the validation volume, ZF-Micro3, used solely for checkpoint selection. The rest of this section describes how that synthetic data is generated.

#### 4.2.1 Background

Here we briefly provide further methodological context for the simulator itself.

Approaches to synthesizing training data for segmentation and morphological analysis divide broadly into two families. Deep generative techniques ^72–77^ learn the image distribution from real volumes, and have been extended to branching structures such as neurons ^78,79^ and to thin and elongated biological structures generally ^80^. Rule-based approaches instead construct the required data directly from a series of hypotheses, and have been used to generate realistic microscopy images of cells ^81–85^, to create generic branching structures ^86^, and to augment data for neuron reconstruction ^87^. We take the rule-based route. It gives direct control over both the geometry and the imaging physics (the two things domain randomization needs to vary aggressively) and, unlike a learned generative model, it requires no real data to fit. It should be noted that for a particular application, one may nevertheless desire to use real data to determine optimal generation parameters, as with our CANVAS detector (see ‘CANVAS detection’).

#### 4.2.2 Simulator

Here we describe our rule-based method, constructing sufficiently realistic image-label pairs of branching objects from primitive computer graphics. Our implementation of the synthetic data generation pipeline is in Julia ^48^. The fundamental object in our constructions is a *process*, which plays the role of a generic branch in an arborized structure. Each process is defined by a Bézier curve whose control points are generated by a random walk in spherical coordinates such that the radius grows by a fixed step at each node while the polar and azimuthal angles are perturbed by small random increments. We place tight bounds on those increments to prevent the curves from looping back on themselves. The curve is then given a random 3D rotation and sampled into a series of break points. Between consecutive break points we place a cylinder whose radius decreases geometrically along the process, producing a tapered branch. To create a more detailed branching structure, we further construct *sub-processes*, which are simply shorter, thinner processes grafted onto randomly chosen break points of a parent process. A full object, for example a single microglial cell, is built by generating a given number of independently rotated processes together with their sub-processes; an explicit *soma* is added as a ball of random radius at the origin.

Cohorts of cells are assembled by modeling a single microscope acquisition. We sample one magnification and one axial (*z*) anisotropy per image, which together set each cell’s physical size and axial squish, and, along with a sampled cell density, the number of cells present. Cells are scattered uniformly across the canvas and then separated by a push-apart relaxation that resolves overlapping bounding boxes. Cells are deliberately allowed to straddle the image edge so that cropping at training time can generate realistic cut-off cells.

Quantizing the geometries into voxels is fast since each cylinder or sphere is ultimately reduced to its axis-aligned bounding box. The image array is formed from Gaussian-type kernels centered on these boxes, which are modulated by intensity-scaling factors that vary per cell and per segment, and each kernel is multiplied voxel-wise by clipped Gaussian noise (the multiplicative kernel noise of Supplementary Table 1). The soma is rendered using a flatter kernel, though a generally brighter cell center is achieved naturally by the combination of overlapping processes.

We apply a series of intensity augmentations including per-cell gamma adjustment. We apply further augmentations to simulate realistic cell imperfections, most notably *gaps* in processes. This is achieved by dimming a contiguous run of segments by a given factor. The image is then, with some probability, convolved with a mathematical point spread function ^88^, each of which is generated from a sampled numerical aperture, refractive index, emission wavelength, and pixel spacings. All PSFs that will be used in a particular batch are pre-calculated, then sampled randomly for each image. Finally, a fractional Brownian motion background^89^ is added and scaled so that the image attains a sampled target signal-to-noise ratio.

By iterating over each box we generate the label array, writing each cell’s integer label into the ellipsoid inscribed in the box. This approximates the Gaussian signals that create the image more closely than a filled box. A separate soma instance-label volume is emitted alongside the cell labels; it is unused by the generalist model and supplies the center targets for the CANVAS detector. Refer to Fig. 2 for an overview of the synthetic data generation pipeline from geometry to final images.

Our final simulator exposes around fifty tunable parameters. Most are set by defining a range, which is then sampled at runtime to create the image (uniformly, except for magnification, which is sampled log-uniformly, and the immersion refractive index, which is resampled to remain at least as large as the sampled numerical aperture); refer to Supplementary Table 1 for the full list of parameter ranges. Our approach operates under the hypothesis that the final synthetic images should be created with realism in mind, but need not be so realistic that an expert would be unable to tell them apart from real images, consistent with the domain-randomization principle ^40,41^.

#### 4.2.3 Synthetic Training Data

Using the simulator described above, we produced a synthetic training set of 48 image/label pairs from a single fixed random seed. Each volume is (*Z, Y, X*) = (96, 384, 384) voxels. To mimic the range of real acquisitions, images are written at both 8 and 16 bit depth. Representative final images from this set are shown in Fig. 2b.

Each image samples its own parameters independently from broad but plausible ranges, chosen heuristically. In practice, one could match the domain of a specific target, as the CANVAS detector does (see ‘CANVAS detection’). Because the sampled magnification dictates how many cells fit within the field of view, the number of objects per image varies widely, from a single large cell up to the cap of 150 small cells (median 3, mean 21), for a total of 987 labeled cells across the dataset. The labels are sparse, occupying only ∼0.3% of voxels on average.

Generation is inexpensive. On a single CPU thread the 48 images took roughly 7 minutes, preceded by a one-time ∼2 minute precomputation of a pool of 50 PSFs. Because each image is rendered independently, the process can also be parallelized trivially across threads. The complete list of parameter ranges is given in Supplementary Table 1.

### 4.3 Segmentation Test and Validation Data

To evaluate ArborSeg we assembled a diverse set of real 3D volumes spanning multiple cell types, species, and microscopes (Extended Data Table 2, Extended Data Fig. 8a). None of these volumes are used to train the model. A single volume, ZF-Micro3, is the validation volume excluded from both training and testing and used only for checkpoint selection (Extended Data Fig. 8b). The remaining eight volumes form the test set, and we refer to them as the test volumes. ZF-Micro3 was collected from a specimen distinct from every test volume. Among the test volumes, ZF-Micro1 and ZF-Micro2 are two fields from a single acquisition; all others come from distinct specimens. On those two volumes, the annotated-real arm of each method is therefore trained on a second field of its test specimen, a small advantage the synthetic arm does not have. Ground truth for the test volumes was obtained by having expert annotators (defined as users who regularly work with that tissue and cell type) trace cells in 3D using the label tools in napari ^57^, with or without some machine-learning assistance (APOC ^90^ or Imaris (Oxford Instruments)). Expert annotators confirmed fidelity of final ground truth annotations. Detailed sample preparation, staining, clearing, and imaging protocols for each dataset are given in the Supplementary Methods.

### 4.4 Model Training

We trained on the 48 synthetic volumes described above, each of size ZYX = (96, 384, 384). Intensities are normalized to [0, 1] and the network is trained on (64, 256, 256) crops. To counter the extreme sparsity of the labels, crops are foreground-biased. Each time a training volume is loaded, four crops are drawn from it. Each crop is centered on a labeled cell voxel with probability 3/4 and on a background voxel otherwise. We apply a standard set of spatial and intensity augmentations from MONAI ^59^ (built on PyTorch ^91^) at training time, including elastic deformation, flips, rotations, zoom, bias-field and contrast perturbations, and additive noise. The choice of 48 images was fixed by a simple offline sweep over the number of training images and the network width (Extended Data Fig. 1). The generalist model’s configuration was selected as the grid cell that maximized wSBD on the validation volume ZF-Micro3 among the eight-filter configurations, which occurred at 48 images.

We demonstrate the applicability of our synthetic data by using a small, stock network coupled with a straightforward training strategy. In particular, we use the SegResNet ^58,92^ from MONAI, an encoder– decoder in the U-Net family ^93,94^, configured to predict foreground/background with only 0.75M learnable parameters. Self-configuring frameworks such as nnU-Net ^95^ do not fix a parameter count a priori but the 3D U-Nets they generate are routinely one to two orders of magnitude larger. VesselFM, for instance, uses MONAI’s re-implementation of the nnU-Net U-Net architecture ^46^, which has 31,418,977 parameters, roughly forty times ours. The synthesis-trained sOCT U-Net of Chollet et al. uses 7.4 × 10^6 43^, about ten times ours. ArborSeg’s generalist model has 747,602 learnable parameters (8 initial filters, residual blocks (2, 2, 2, 2) down and (1, 1, 1) up, group normalization, transposed-convolution upsampling; Figure 5b), and the CANVAS center-heatmap variant, which adds one output channel to the final 1 × 1 × 1 convolution (Extended Data Fig. 7a), has 747,611. The fine-tuned VesselFM and Cellpose-SAM networks of the benchmark (Figure 3c) hold 31.4 M and 304.6 M (Figure 5d). We optimize the Tversky loss ^96^ with *α* = *β* = 0.5 (equivalent to the Dice loss on the foreground channel; Figure 5c) using AdamW ^60^ at a fixed learning rate, with mixed precision and gradient clipping. Training was distributed across 8 NVIDIA RTX A6000 GPUs, with an effective batch of 64 crops per optimization step, for at most 50 epochs with early stopping monitored on the validation volume (ZF-Micro3). The final checkpoint was then selected offline as the one maximizing the weighted symmetric best-Dice against ZF-Micro3 across saved epochs. The selected model is the epoch-19 checkpoint of a run that took approximately 53 minutes of wall-clock time.

For predictions, we use sliding-window inference with ROI size (64, 256, 256) and 25% overlap, yielding a semantic foreground/background map; instance labels are then produced by the tiling and consolidation pipeline described above. Intensities are min–max normalized to [0, 1] per *pipeline tile* rather than per volume, so on volumes large enough to be decomposed into more than one tile the input scaling depends on the tiling. This differs from training, where each volume is normalized once before cropping. Full training details are given in the Supplementary Methods.

### 4.5 Experiments

#### 4.5.1 Benchmark comparison

To place ArborSeg’s segmentation engine in context, we evaluate it against a spread of segmentation approaches, from classical filters to fine-tuned generalist models, on the eight test volumes (Figure 3a,b). Our experiments test whether a model trained purely on our synthetic data can match one trained on real hand-annotated volumes, so ArborSeg, VesselFM and Cellpose-SAM are each run in two arms. In the *annotated-real* arm we use a leave-one-out protocol; for each held-out test volume the method is trained on the remaining real volumes, with the training checkpoint selected on ZF-Micro3 (using the wSBD metric described below), and evaluated on the single held-out volume. In the *synthetic* arm we instead train a single model on synthetic data from our simulator, trimmed to the same training budget as the annotated-real arm and apply it to every test volume. Matching the budget isolates the effect of the data source from the amount of training. For ArborSeg, whose synthetic arm is the generalist model, the two budgets are comparable rather than identical (Supplementary Methods). Across all methods ZF-Micro3 is used only for checkpoint selection and never appears as a training or test volume.

For every benchmarked method, the large-neuron Mus-RGC volume is evaluated at an isotropic 2× downsample, with the predicted labels upsampled to native resolution and scored against the full-resolution ground truth. This matches ArborSeg’s default setting for large volumes and places all methods on the same footing on that volume, rather than giving ArborSeg alone the benefit of the coarser level.

The Basic, Algorithmic, and ArborSeg pipelines are each bundled in the larger ArborSeg tool and share the same postprocessing, which removes predicted objects smaller than 512 voxels. The one exception is ZF-Micro40x, where the minimum is 32 voxels for every method we post-process, including the matched post-processing applied to every VesselFM model. Three of ZF-Micro40x’s six annotated cells are smaller than 512 voxels, so at that threshold no method could recover them and the volume would no longer test whether small cells are found at all. The value 32 was not tuned to favour any method, but it was chosen with the labels in view. Supplementary Table 4 re-scores ZF-Micro40x at a minimum size of 512 voxels and we find that no method’s mean wSBD over the eight test volumes changes by more than 0.03. Further, the ranking of the leading methods and the synthetic-versus-real margin are unchanged.

##### Metrics

Throughout the main text we lead with two complementary instance-level scores, both built on symmetric best-Dice (SBD) matching ^49^. We use the volumetric *weighted* SBD (wSBD) and the skeleton version (w-skel-SBD). Extended Data Table 1 adds their unweighted counterparts, voxel-level agreement, and two detection-level counting scores, and Supplementary Table 3 reports the raw per-volume object counts behind them. Since the choice of these core metrics shapes every comparison in this paper, we set out the reasoning before the definitions. Three properties are needed for arborized cells.

###### The score should compare instances

Voxel-level agreement is blind to over-segmentation, i.e. a prediction that shatters a cell into hundreds of fragments occupies almost the same voxels as one that recovers it whole. SBD matches objects, and because it is symmetric with respect to ground truth and prediction (Eq. (4)), it punishes both over- and under-segmentation.

###### It must not be dominated by the smallest objects

Several test volumes contain either a small number of full objects, or a large number of small, cropped objects. In these cases, a plain mean would cause the smaller objects to dominate. Weighting each object by its size instead asks how much of the annotated material a method recovers. That weighting is our own modification and could in principle favor a method that captures large cells at the expense of small ones, so we report the unweighted scores beside it (Extended Data Table 1); the ordering of the leading methods is unchanged under both.

###### Volumetric overlap alone is not enough

Most of a cell’s volume lies in its soma and thick proximal branches, so a prediction can score well on wSBD while missing the thin distal processes entirely. w-skel-SBD replaces the Dice with the topology-aware clDice ^50^ and weights by skeleton length, so tracing the arbor is scored explicitly.

This treats the task as instance segmentation and pairs a volumetric overlap score with a topology-aware one, as recommended for problem-aware validation ^97^. That framework also puts a detection metric first in the instance-segmentation pathway, so that a method which fragments a cell is punished for each piece. We report two such scores in Extended Data Table 1 but do not rank on them since a detection score is pass/fail per object, and at IoU ≥ 0.5 no method on these data exceeds 0.26, so it separates methods far more coarsely than the continuous scores do.

Denote the ground-truth objects of a volume by 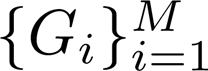 and the predicted objects by 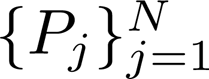 denotes the number of voxels in a set. Let the overlap between a ground-truth object *G_i_* and a predicted object *P_j_* be the Dice coefficient

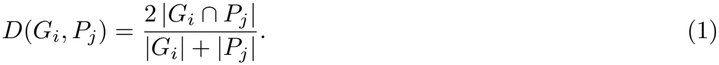

The predicted object that “best” matches *G_i_* is

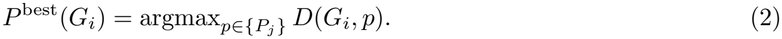

Similarly, the ground truth object that “best” matches *P_j_* is

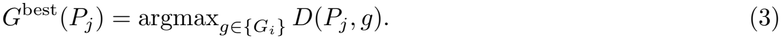

Note that *G*^best^(*P* ^best^(*G_i_*)) is not equal to *G_i_* in general (and similarly under interchange of *P* and *G*). One can take *M* = 2*, N* = 1 with *G*_1_*, G*_2_*, P*_1_ being spheres with |*G*_2_| >> |*G*_1_| and *G*_1_ ∩ *G*_2_ = ∅ and *G*_1_ ⊂ *P*_1_*, G*_2_ ⊂ *P*_1_. Then, *P* ^best^(*G*_1_) = *P* ^best^(*G*_2_) = *P*_1_, but *G*^best^(*P*_1_) = *G*_2_. To account for this, i.e. to punish instance segmentations whose objects’ best match is not reversible under interchange of ground truth and predictions, SBD is defined as

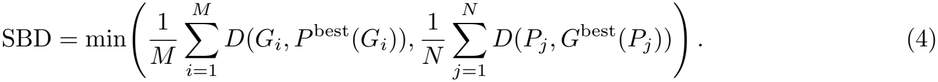

The size-weighted variant of SBD introduced above is our own modification and is not part of SBD as defined by Scharr et al. ^49^. We define *Weighted SBD* (wSBD) as

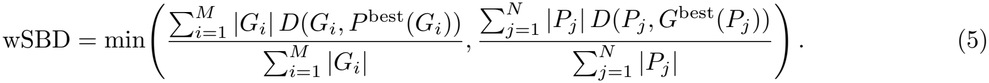

*Weighted skeleton SBD* (w-skel-SBD) is built in exactly the same way as wSBD, but measures topological rather than volumetric agreement. The Dice is replaced by the clDice ^50^ and objects are weighted by skeleton length rather than volume. Writing *S*(*·*) for an object’s skeleton (centerline), the clDice of a pair is the harmonic mean

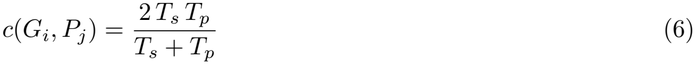

of the topological sensitivity *T_s_* = |*S*(*G_i_*) ∩ *P_j_|/|S*(*G_i_*)| and precision *T_p_* = |*S*(*P_j_*) ∩ *G_i_|/|S*(*P_j_*)|, i.e. the fractions of the ground-truth and predicted skeletons that fall inside the opposing object; note that *c* is symmetric in its two arguments. Because the topological best match need not coincide with the volumetric one, it is taken here with respect to clDice,

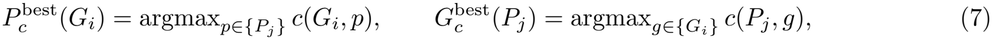

so that, weighting each object by its skeleton length,

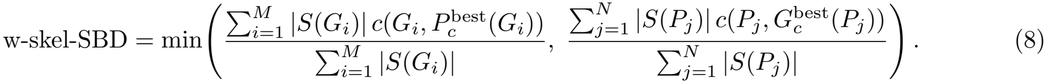

##### Detection scores

Two counting scores are reported per method in Extended Data Table 1. For 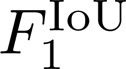 a predicted object counts as a true positive when its intersection-over-union with a ground-truth object is at least 0.5; above that threshold each object can match at most one partner, so the assignment is unique. For 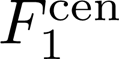, predicted and ground-truth centroids are matched nearest-first within a fixed *physical* distance of 5 *µ*m, computed from each volume’s own voxel spacing (Extended Data Table 2) because axial sampling varies tenfold across the test set; the CANVAS benchmark instead matches within 5 voxels of its single 4 ×1.8 × 1.8 µm grid. Unmatched predictions are false positives and unmatched ground-truth objects false negatives, so a method that splits one cell into 300 pieces earns at most one true positive and 299 false positives. ArborSeg’s synthetic arm leads every method on both detection scores.

##### Voxel-level agreement

The Matthews correlation coefficient ^98^ (MCC) is reported per method in Extended Data Table 1. It measures agreement between the predicted and annotated foreground masks voxel by voxel rather than object by object, using all four entries of the confusion matrix, which is what keeps it informative on class-imbalanced volumes ^99^. We report it because it is the score most commonly quoted for semantic segmentation, but we do not rank on it, because voxel-level agreement is blind to over-segmentation. E.g. the random forest described below attains an MCC of 0.79 on the Mus-RGC volume, at the smallest annotation budget, while predicting 308 objects for 2 annotated cells.

##### Basic

A classical, training-free ridge-filter and thresholding pipeline applied to each test volume, in the spirit of the intensity-thresholding pipelines widely used to segment glia ^10–17,100^. Intensities are rescaled to [0, 1] and passed through a multiscale Sato tubeness filter ^19^ and a median filter; the response is thresholded at a fixed fraction of its Otsu level, optionally morphologically closed, and split into instances by connected-component labeling followed by small-object removal. The filter scales, threshold fraction, closing radius, and minimum object size are a single shared default set, applied identically to every volume apart from the ZF-Micro40x minimum object size noted above, and are not tuned against any volume’s ground truth. The pipeline runs tile-by-tile on the GPU, using RAPIDS ^101^ for GPU-accelerated array and image operations, so the same procedure applies across the differently sized test volumes.

##### Algorithmic

A classical, training-free vesselness pipeline built on a Hessian-eigenvalue enhancement filter ^20^, following a long line of Hessian/vesselness enhancement methods for tubular and branching structures ^18,21–23,102,103^. At each of several scales the filter examines the local Hessian eigenvalues and forms a regularized vesselness measure, which is designed to respond uniformly along tubular structures even where their contrast is weak, and the maximum response over scales is retained. The enhanced volume is intensity-compressed to lift dim processes, masked at a positive vesselness response, optionally morphologically closed, and reduced to instances as in the Basic pipeline, sharing the same evaluation framework and the same shared, non-GT-tuned defaults.

##### Cellpose-SAM

The Cellpose-SAM generalist ^28^, which adapts the Segment Anything Model ^104^ to cellular images, was fine-tuned. Because the model is 2D, the *training* set is built by slicing each volume along the three orthogonal planes, with the axial spacing upsampled per volume to match the lateral resolution, and slices containing no labeled objects are dropped so training is not dominated by empty planes. At test time we use Cellpose’s own volumetric inference rather than fusing orthogonal planes ourselves. In the *annotated-real* arm we fine-tune on the slices of the other volumes under the leave-one-out protocol (Figure 3b) and test the held-out volume at its own anisotropy. In the *synthetic* arm we fine-tune once on synthetic slices trimmed to the full real slice budget and apply the resulting model to every test volume. Each fine-tune saves a checkpoint every epoch and keeps the one with the best wSBD score on a full 3D reconstruction of ZF-Micro3. Both arms are compared against the stock (zero-shot) model, and 3D masks are reconstructed at test time with Cellpose’s native volumetric inference under a single fixed set of thresholds. We additionally evaluate the stock Cellpose3^53^ generalist (the cyto3 model, in the Cellpose lineage ^27^) applied zero-shot. That is, native 3D inference on each test volume, supplied with the volume’s axial anisotropy and the median ground-truth object diameter, without any fine-tuning. A per-volume grid search over these stock models’ inference hyperparameters (the cell-probability threshold, minimum object size, and flow parameter), tuned directly against each test volume’s own ground truth, does not significantly increase their performance (Extended Data Fig. 3; Supplementary Methods).

##### Omnipose

Omnipose ^31^, a morphology-independent method in the Cellpose family, applied off-the-shelf. Its pretrained bacterial-fluorescence model (`bact_fluor_omni`, a 2D model) is run zero-shot on each test volume through Omnipose’s built-in volumetric (`do_3D`) inference, given the per-volume axial anisotropy and the median ground-truth object diameter, with the mask threshold lowered to recover dim processes. No fine-tuning or per-volume supervision is used.

##### StarDist

The StarDist star-convex detector, applied off-the-shelf in two variants. In 3D we run the pretrained star-convex-polyhedra model ^30^ (`3D_demo`) on each percentile-normalized volume. In 2D we run the versatile fluorescence star-convex-polygon model ^29^ (`2D_versatile_fluo`) slice-by-slice and link objects across adjacent planes by best-IoU stitching (threshold 0.25) into 3D instances. Neither variant is fine-tuned.

##### micro-SAM

The automatic instance segmentation of micro-SAM 2^52^, which builds on SAM 2.1^105^. We apply its released light-microscopy generalist (`hvit_b_cells, micro_sam 2.0.2`) zero-shot to each test volume in its 3D mode with default settings. micro-SAM produces instances directly, and we score those without ArborSeg’s post-processing. The larger `hvit_l_cells` model scores lower (mean wSBD 0.11 versus 0.16).

##### VesselFM

VesselFM ^46^, a pretrained 3D vessel-segmentation foundation model, fine-tuned through its native fine-tuner on foreground-biased 128^3^ patches cut from isotropically resampled volumes. We again run an annotated-real leave-one-out arm and a compute-matched synthetic arm (Figure 3b), giving both the same fixed optimization budget and trimming the synthetic patch pool to match the real one. Each is compared against the zero-shot model. The checkpoint we report for each arm is the one scoring highest on ZF-Micro3 by the fine-tuner’s own validation Dice. VesselFM outputs a semantic foreground map rather than instances, so for every VesselFM model we form instances by applying the instance post-processing that ArborSeg itself executed, namely connected-component labeling followed by removal of objects below the same per-volume minimum size. This ensured that it was scored (and shown in Figure 4) on equal footing with the instance-aware methods. VesselFM’s inference settings (foreground threshold, percentile normalization, test-time augmentation) were left at their defaults.

##### CellSeg3D

The self-supervised WNet3D model of CellSeg3D ^51^, applied zero-shot from its released checkpoint through the napari plugin, with no fine-tuning. That checkpoint was trained without labels on mesoSPIM light-sheet volumes (0.63× zoom) of cleared mouse cortex in which neurons are endogenously labeled by TPH2-tdTomato ^51^. CellSeg3D generates instances directly through its own built-in instance segmentation, and we report those. Its instance-step parameters are tuned per volume against that volume’s ground truth (Supplementary Table 5).

##### ArborSeg

The ArborSeg segmentation engine, in two arms. In the *synthetic* arm we take the generalist model, trained only on synthetic data, and apply it directly to every test volume. Sliding-window inference yields a semantic foreground map, which the pipeline’s instance post-processing resolves into labeled cells, and this is our reference model. In the *annotated-real* arm we retrain the identical recipe under the leave-one-out protocol across the eight annotated volumes, so that for each fold the network is trained on the other seven real volumes in place of synthetic data and tested on the one held out. Both arms share the same architecture, Tversky loss, foreground-biased cropping, and augmentation (see ‘Model Training’), and each fold reuses the same training schedule with early stopping and offline checkpoint selection on ZF-Micro3, so that the training data is the primary intended difference between them.

##### Methods not benchmarked

The space of glia and neuron segmentation tools is far larger than any single study can cover, so our panel is meant to be representative; Extended Data Table 3 lists all methods named in the Introduction. Hand-tuned three-dimensional recipes, whose thresholds and shape parameters are set per dataset, are representative; 3DMorph ^12^ by the Basic pipeline, TuFF–BFF ^22^ by the Algorithmic pipeline and MIC-MAC ^106^, which builds on a trained ilastik pixel classifier, by the random forest. AnyStar ^42^ shares StarDist-3D’s star-convex shape prior which is less appropriate for arbors. The other methods we left out fall into three groups.

First, we do not benchmark methods with no released general-purpose trained model ^34,43^.

The second does not address the task. Many microglia pipelines operate on two-dimensional sections or whole-slide histology, often tied to a particular stain or workflow ^32,36–38,107,108^, are two-dimensional or platform-specific ^109^, are tied to a particular specimen and stain ^13^, or produce skeleton traces and population-level measures rather than the dense per-cell instance masks scored here ^100,103^.

The third is runnable but aimed at a different problem, or needs inputs our volumes do not provide. PrestoCell ^26^, also a three-dimensional microglia segmenter, is semi-automated and splits touching cells using a separate nuclear channel, which our single-marker volumes lack. NeurINO ^110^ targets neuron *reconstruction* (tracing) on different data. The light-sheet foundation model of Scheinfeld et al. ^111^ is concurrent work releasing weights for voxel-wise binary segmentation of plaques, nuclei and vessels, not arbor instances.

#### 4.5.2 Random forest

The random forest is an in-image annotation-effort baseline in the spirit of interactive trainable classifiers such as ilastik ^54^ and Trainable Weka Segmentation ^55^, which have been used to segment glia ^106^, as have supervised pixel classifiers on commercial platforms ^109^. We run our own scriptable random forest rather than those tools themselves because tracing accuracy against effort requires the labeled-voxel count to be set exactly and resampled many times at each budget, which is difficult with brush-stroke annotation in a graphical interface.

For each volume we compute a bank of roughly thirty multiscale intensity, edge and texture features. For a given annotation budget *N*, we select *N* voxels from the ground truth labels according to an annotation-sampling procedure described below. The classifier is then trained on the subset of features corresponding to those *N* voxels. The final inference is computed by running this trained classifier on *all* features to obtain a semantic segmentation for the entire image, followed by connected-component labeling and removal of objects below a minimum size to get instances.

The most straightforward way to sample annotations is to choose foreground/background voxels uniformly at random. We found that this does not lead to the intuitively expected behavior that a higher annotation budget should (usually) give a higher score on a given metric. We therefore designed a procedure intended to more faithfully reproduce the manner in which human annotators work, with the caveat that it is still a rough approximation.

First, the annotation budget is split evenly between foreground and background voxels. For the foreground half, the ground truth objects are put in a random order and the budget is spent by walking that order, exhausting one cell’s voxels before starting the next. Hence, a small budget labels a few cells completely instead of dusting a handful of voxels across all of them. Voxels within a cell are themselves shuffled, so a budget that runs out mid-cell leaves that last cell partially labeled.

The background half is split evenly between *near* and *far*. Near background is whatever is still unclaimed within three binary dilations of an object, assigned exclusively to each object in that same shuffled order, so it forms the thin collar an annotator paints while outlining a cell. Far background is everything left over, standing in for the broad strokes placed in empty space. If either pool runs dry the remainder passes to the other.

We sweep the annotation budget from 10^2^ to 10^5^ voxels with ten independent draws at each level, tracing accuracy against a proxy for hand-labeling effort (Figure 3e and Extended Data Fig. 4). To express a budget as annotation time, we convert voxels to hours at 23,650 labeled voxels per hour, the rate measured on ZFL-Micro, whose 118,250 foreground voxels took five hours to annotate. Actual annotation time will vary across images with their clarity and the size of the objects they contain.

Two caveats attach to the Mus-RGC panel. The random forest runs at full resolution (compared to the downsample that the metrics of Extended Data Fig. 2 are computed at) and Mus-RGC also holds only two annotated neurons, of substantially different volume, so the value of the weighted metrics depends significantly on which object is annotated first.

#### 4.5.3 CANVAS detection

Our detection benchmark is the microglia (IBA1) split of CANVAS ^47^. A predicted cell counts as found if its center lies within 5 voxels (9 µm laterally, 20 µm axially) of an annotated center, and we report the F1 score of these matches. To train the detector, we generate 48 volumes with our simulator, with its cell density and anisotropy set to match the target data. The network is ArborSeg’s SegResNet with one added output channel, trained to place a Gaussian peak at each synthetic soma while its original channels still segment the arbor (Extended Data Fig. 7a,b). Detected cells are the local maxima of this output. One of the three annotated regions is used to measure the density and anisotropy, choose the training epoch and set the detection thresholds. We report the mean F1 score on the other two regions, which were held out end-to-end. We compare against the generalist ArborSeg model, taking the centroid of each segmented cell, and against the result reported in the CANVAS study for its detector trained on manually annotated real data.

#### 4.5.4 Compute-time scaling

To measure how the pipeline’s wall time and peak memory grow with the data, we run it end to end on synthetic tile grids of 4.8 to 137 GB at three cell densities, on an eight-GPU server and on a profile limited to 16 GB of host RAM and a 4 GB GPU, and additionally time the segmentation stage on one to eight GPUs. The setup and results are given in the Supplementary Methods and Extended Data Fig. 6.

#### 4.5.5 Forward-pass timing

For Figure 5d we give each network one forward pass on its native inference patch, at batch size one on a single A100 GPU: ArborSeg’s SegResNet on 64 × 256 × 256 voxels in fp32, VesselFM’s DynUNet on 128^3^ voxels in fp32, and Cellpose-SAM on one 256^2^ tile in its default bfloat16. Each time is the median of fifty passes after ten warm-up passes and is divided by the number of voxels in the patch. Because only a single pass is timed, the result does not depend on settings a user would choose, such as window overlap, batch size or tiling. The input is a synthetic tile from the scaling experiment, since a network’s cost does not depend on image content. The weights are the fine-tuned checkpoints of one leave-one-out fold, whose architectures are identical to the stock models.

Applied to a whole 256 × 512 × 512 volume with the inference settings of our benchmark, the same networks spend 1.0, 4.3 and 124 s in forward passes. These totals also include the overlap between sliding windows (25% for ArborSeg, 50% for VesselFM) and, for Cellpose-SAM, the three orthogonal stacks of slices that its volumetric mode processes.

### 4.6 Applications

The datasets of Figure 1a–e were processed with the generalist model in the default setting. The two IBA1 mouse datasets of Figure 1f–h were instead processed with the center-heatmap network built for the CANVAS benchmark and described above, which gives soma-seeded instances for the coronal section and soma detections alone for the whole brain.

#### 4.6.1 Adult zebrafish brain

The adult zebrafish brain of Figures 1a and 6a,b, prepared as described in the Supplementary Methods, was imaged by light-sheet microscopy in three channels at 2.5 × 0.253 × 0.253 µm voxels and stitched to a 781 × 18,581 × 11,433-voxel OME-Zarr. It was segmented at full resolution on eight GPUs and registered by mutual information on its autofluorescence channel to the 4 µm adult zebrafish brain atlas ^61^. The census keeps the 54,732 segmented objects that overlap the registered atlas. We retained as cells the 28,823 of these whose bounding box measures 10 to 100 µm on a side (the cube root of its volume) and whose mean intensity in the microglia channel is at least the mean background intensity, measured around all objects in their bounding boxes. Most of the 25,909 dropped objects are smaller than 10 µm (15,881) or fall below the background mean (9,918). Per-region density is the retained count divided by the region’s registered volume. Regions are ranked by the median Sholl AUC of their cells, with a distribution-free 95% confidence interval from the order statistics *n/*2 ± 1.96√*n/*2; cranial nerves, nerve roots and the atlas’s unassigned (“unknown”) regions are not ranked.

#### 4.6.2 Larval zebrafish brain

The 14 dpf larval brain of Figures 1b and 6i has 2.5 × 0.62 × 0.62 µm voxels. Of the 307 segmented objects, 216 were retained; the rest fell below an in-mask signal-to-noise floor of 2, which we chose by inspection to remove traces along the specimen edge. The pH3^+^ nuclei on the second channel were segmented by difference-of-Gaussians blob detection, followed by a seeded watershed that splits touching nuclei and per-object size and intensity cuts. A microglial cell and a nucleus are in contact when some nucleus voxel lies within 1.24 µm of some microglia voxel.

#### 4.6.3 Human cortical microglia

The human cortical microglia of Figures 1c and 6e,f are 12 confocal stacks from donors A and B (Supplementary Table 6; tissue preparation and imaging in Section 5.7.9), three stacks in each of cortical layers 2/3 and 5 per donor. Each stack has 62–74 planes of 1,024 × 1,024 pixels at 0.346 × 0.284 × 0.284 µm. Each stack was segmented with the generalist model at pyramid level one, a 2 × 2 × 2 linear downsample that the benchmark of Figure 3c also uses for Mus-RGC Ṫhe labels were then upsampled to the native grid.

The per-object morphometrics described below were computed for every object. Because the sections are thinner than a microglial territory, most objects are processes of cells whose soma lies outside the section. A soma filter keeps an object as a cell when its mask fits a sphere of radius at least 1.8 µm and it has at least eight branch points, or when it has a volume of at least 600 µm^3^ and at least fifteen branch points (counted as in ‘Downstream recovery of per-cell measurements’).

Per-cell statistics are medians over the cells of a stack that do not touch the stack border. The six stacks of each donor are its replicates, and the two donors are compared by a two-sided Mann–Whitney U test. Total skeleton length per mm^3^ of imaged tissue uses every object, so it does not depend on the filter, whereas the soma count per mm^3^ counts only the cells that pass it.

#### 4.6.4 Oligodendrocyte precursors

The oligodendrocyte-precursor stack of Figure 1d was imaged at 40× with 0.26 × 0.094 × 0.094 µm voxels and segmented at pyramid level two, a 4 × in-plane downsample to 0.38 µm pixels. Small objects were then filtered out in the ArborSeg application, leaving 20 cells.

#### 4.6.5 Retinal ganglion cell

The retinal ganglion cell of Figure 1e (preparation in ‘Mouse Neurons’) was imaged with 0.21 × 0.057 × 0.057 µm voxels. The last 64 of its 79 planes were segmented at pyramid level one, a 2× in-plane downsample to 0.11 µm pixels. The result was edited with the ArborSeg application’s tools as follows: objects whose longest principal axis was less than 6.3 times their shortest were removed, gaps of up to 14 voxels between the remaining objects were bridged, the mask was extended by hysteresis thresholding, and the largest object was kept. The edits mostly filled in the soma, which the network had largely left out. Outside the soma, 91% of the cell’s voxels are ArborSeg’s output unchanged.

#### 4.6.6 Mouse coronal section

The mouse coronal section of Figures 1f,g and 6c,d (preparation in ‘Mouse Brain Section’) was imaged at 20 × with 0.1725 µm pixels, in 16 planes at 1 µm. It was segmented in 3D with the CANVAS detection network (Extended Data Fig. 7a), which supplies both a foreground mask and soma centers. The foreground mask is the arbor output, run at 0.25 × 0.25 × 0.5 µm. The mask covers nearly all visible processes but also some background haze, which the soma-seeded watershed and the 45 µm cap below keep from merging neighboring cells. The soma centers are the local maxima of the heatmap output, run at 1 × 1 × 2 µm, that score at least 0.8. The resampling scales and the seed threshold were chosen by inspection on one 353 µm window and then applied unchanged to the whole section. Each soma seeds a 3D watershed of the smoothed intensity inside the mask, each basin is trimmed to a 45 µm radius around its soma, and foreground not reached from any soma is discarded, so every instance is one cell with its processes attached. Soma centers are detected once for the whole section, and each tile’s watershed uses every seed within a margin wider than the trim radius, so a cell straddling a tile boundary is seeded identically on both sides. This gives 11,049 instances, of which the 10,993 covering at least eight pixels in projection are reported; the other 56 are seeds whose basin claimed almost no voxels.

Judged qualitatively, the generalist model segments this section less completely. Neither resampling nor intensity preprocessing closes the gap. The heatmap network’s simulator configuration, by contrast, was calibrated to dense IBA1 tissue.

Because the 16 µm slab is thinner than a microglial territory, every arbor is truncated and most processes in the image belong to somata outside the section, which are the discarded foreground. Per-cell skeleton lengths are therefore lower bounds, comparable between regions of the same section but not to whole-cell reconstructions. Skeleton length is the length of the 2D skeleton of each cell’s maximum projection. Branch points per unit length of this skeleton are nearly constant across regions, so skeleton length is the arbor-size measure we report. The section was registered to the Allen CCF ^62^ by DeepSlice ^112^ plane prediction followed by an in-plane affine and B-spline refinement, validated on ventricle overlap. Per-region statistics use the right hemisphere, where image quality is higher, and regions with at least 40 cells. The bars of Figure 6d are the mean and standard error of the per-cell skeleton length over the cells of each region.

#### 4.6.7 Whole mouse brain

The whole mouse brain of Figures 1h and 6g,h is brain 11 (microglia labeled by IBA1) of CANVAS ^47^, which also contains the three annotated regions used in Sec. 2.8. It is a 297 GB OME-TIFF of 1,963 × 10,215 × 7,402 voxels at 4 × 1.8 × 1.8 µm. The CANVAS center-heatmap network was run unchanged over the whole volume in overlapping tiles.

Soma centers are the local maxima of the sigmoid heatmap with a minimum separation of 6 voxels and a threshold of 0.45, the settings selected on the calibration region, and duplicate peaks across tile seams were removed. To exclude background, a tissue mask was made by thresholding a smoothed, downsampled copy of the image. It retains the 3,015,665 peaks inside the brain and gives its 669 mm^3^ volume.

Density is the number of soma centers in a volume divided by the tissue volume it contains, smoothed with a Gaussian to reduce noise. Figure 6g uses 100 µm cubic bins. The 300 µm slabs of Figure 6h use finer bins, and the anterior–posterior profile quoted in the text uses 100 µm coronal slabs.

### 4.7 Downstream recovery of per-cell measurements

To score segmentations by the measurements a user would take from them rather than by overlap alone, we compute six per-object morphometrics identically on every annotated and every predicted object of the eight test volumes, with the pipeline’s per-object statistics settings: voxel volume, Sholl AUC and peak crossings *N*_max_ (shells every 5 µm), total skeleton length, number of skeleton branch points and mean raw intensity inside the mask. A branch point is a place where three or more skeleton branches meet. Skan ^71^ merges adjacent junction voxels, so each split in a process counts once, as does the junction where the processes meet the soma. An object is eligible for a metric when that metric is defined and positive on it. An (annotation, prediction) pair is admissible at tolerance *k* when the two objects share at least one voxel and *|m*_pred_ *− m*_GT_*|/m*_GT_ *≤ k*; true positives are a maximum-cardinality bipartite matching over admissible pairs, false negatives and positives the unmatched eligible annotations and predictions, and *F*_1_ = 2 *TP/*(2 *TP* + *FP* + *FN*) as for the detection scores of Extended Data Table 1. In the volume-weighted variant each true positive and false negative is weighted by the annotated cell’s voxel count and each false positive by the prediction’s. The score therefore measures the fraction of segmented tissue that yields a per-cell number within tolerance. Its matching is the one over the same admissible pairs that maximizes this weighted score, since a count-maximal matching ignores volume and can pair a large prediction with a small fragment instead of the large cell it covers; the weighted F1 is a ratio of matched volumes, so it is maximized exactly by Dinkelbach’s method ^113^. Each score is thus the best achievable over the admissible pairs, so it can only rise as *k* grows, and *k* = ∞, the overlap-only detection F1, is the ceiling. Figure 3f reports the mean over volumes at *k* = 0.5 and Extended Data Fig. 5 gives the full curve in *k*. The Mus-RGC volume is scored at pyramid level one, as in Figure 3c.

### 4.8 Ethics

Human brain donors (Figures 1c and 6e,f; the Hu-Micro test volume) were recruited to the neuropathology core through IRB-approved studies at the University of Washington. All animal procedures were approved by the Institutional Animal Care and Use Committees (IACUCs) of the respective institutions where data was generated: University of Wisconsin–Madison (zebrafish samples, mouse astrocyte sample), the University of Illinois Chicago (mouse retina), University of Colorado Boulder (mouse coronal section), Cold Spring Harbor Laboratory (mouse oligodendrocyte precursor cells) and were performed in accordance with the NIH *Guide for the Care and Use of Laboratory Animals* and all relevant institutional and federal regulations. The whole mouse brain in Figure 1h is from the publicly released CANVAS dataset ^47^ and was not collected for this study.

### 4.9 Statistics and reproducibility

The benchmark of Figure 3c compares deterministic algorithms on a fixed set of volumes. It uses *n* = 8 test volumes containing 2 to 223 annotated cells each (Extended Data Table 2), and each method × volume cell of Extended Data Fig. 2 is a single training run scored on a single test volume. The error bars of Figure 3c and f are the s.e.m. of the per-volume scores, and the shading of Figure 3e is their s.d. The one hypothesis test on this benchmark is the synthetic-versus-real contrast, a matched pair in which the two ArborSeg arms share architecture, loss, cropping, augmentation and schedule and differ only in their training data (see ‘Benchmark comparison’), and is assessed with a two-sided exact sign test over the eight test volumes on each of wSBD and w-skel-SBD.

In the human donors (Figure 6e,f) the stacks are the replicates, six per donor, compared by a two-sided Mann–Whitney U test between the two donors. Because all six stacks of a donor come from the same individual, the test shows that these two donors differ, not that the groups they represent (cognitively resilient donors and donors with dementia) do. The regional means of Figure 6b,d are given ± s.e.m. over the cells of a region of one specimen.

Synthetic data generation is deterministic (random seed 1234; Supplementary Table 1) and network training is seeded (random seed 42; Supplementary Table 2), though distributed mixed-precision training is not bitwise reproducible. Inference from a fixed model checkpoint is deterministic.

### 4.10 Reporting summary

Further information on research design is available in the Nature Portfolio Reporting Summary linked to this article.

## Extended Data

**Extended Data Fig. 1.**
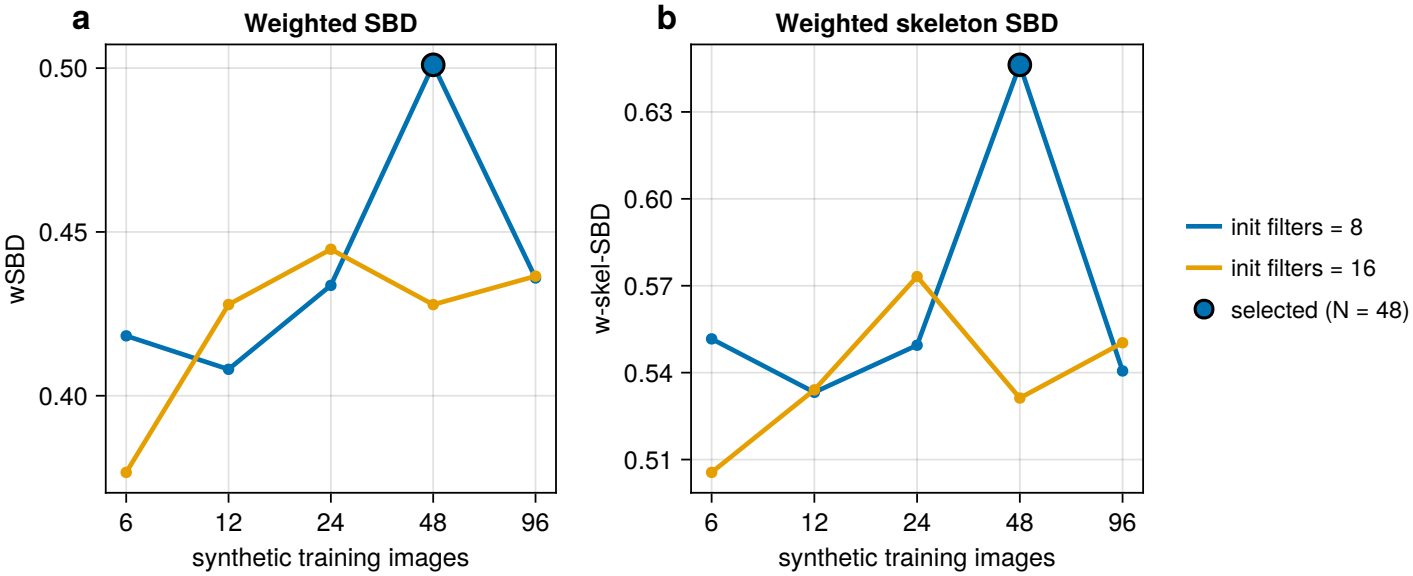
Training-set size and network-width sweep. Mean weighted symmetric best-Dice (wSBD, **a**) and weighted skeleton SBD (w-skel-SBD, **b**) over the eight test volumes of Extended Data Table 2 plus one further, custom-built synthetic image held out from training and used only here. Scores are shown against the number of synthetic training images, *N ∈ {*6, 12, 24, 48, 96*}* on a log_2_ scale, for two SegResNet widths of eight and sixteen initial filters. The grid is step-matched, holding optimization steps per epoch constant so that the comparison isolates image diversity from amount of training. The configuration shipped as the generalist model (*N* = 48, eight initial filters) is ringed. It was selected by wSBD on the validation volume ZF-Micro3 alone rather than from these curves, and independently happens to be the peak on both metrics here. Each grid cell is a single model trained from one seed. These are selection-time scores and are not comparable with Figure 3c. In particular, they average nine images rather than eight, the synthetic image being the hardest at 0.11 wSBD against 0.38 to 0.81 on the test volumes, and score Mus-RGC at full resolution with a larger minimum object size, so the peak here (0.50 wSBD) is below the 0.58 that this same model scores in the benchmark (Figure 3c).

**Extended Data Fig. 2.**
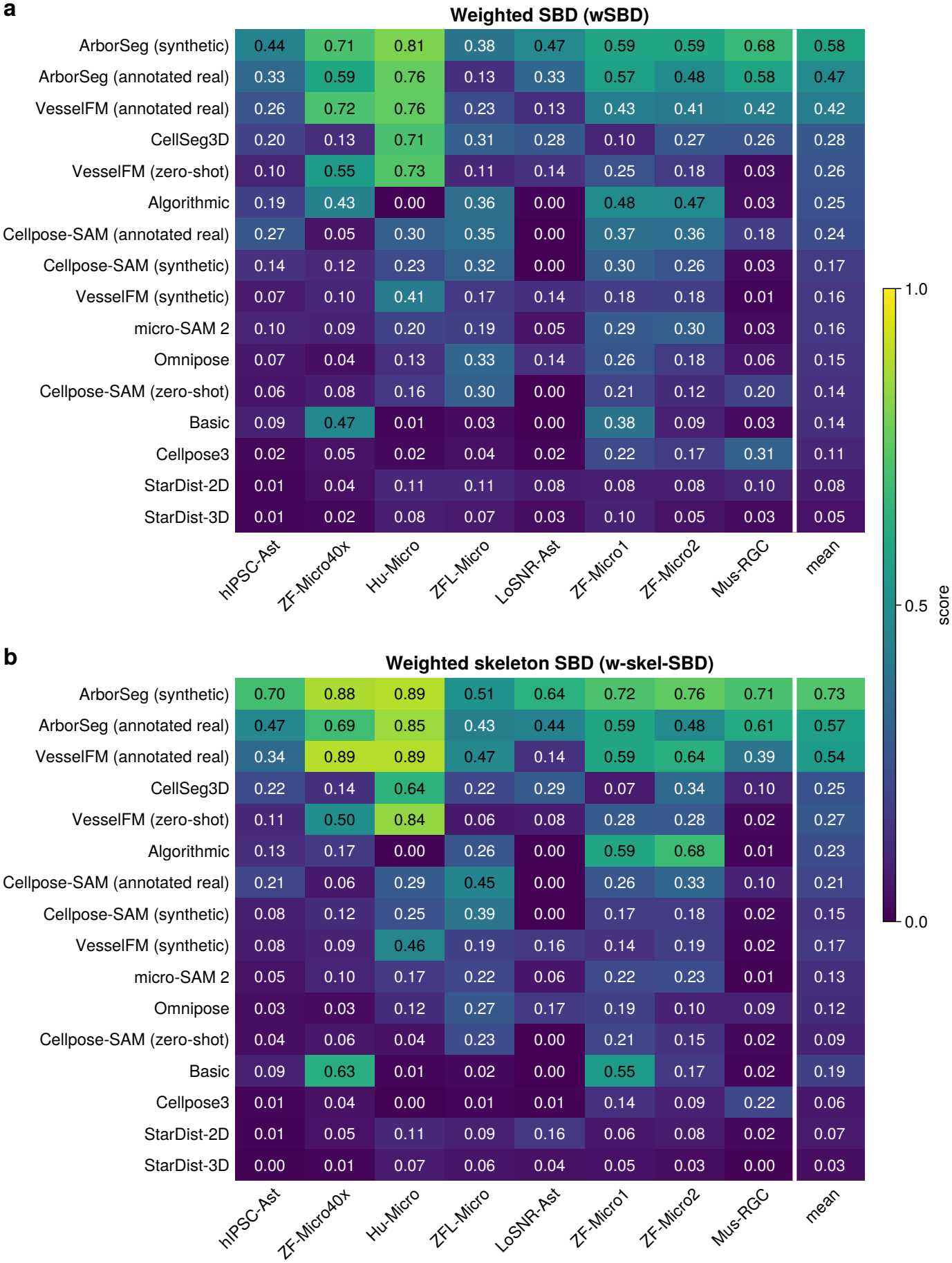
Per-volume benchmark scores. Weighted symmetric best-Dice (wSBD, **a**) and weighted skeleton SBD (w-skel-SBD, **b**) for every benchmarked method on each test volume of Extended Data Table 2 (the validation volume ZF-Micro3 excluded). The means plotted in Figure 3 are shown as the mean over the eight volumes in the final columns. Each cell is the per-image score on a common 0–1 scale (brighter is better); methods are ordered by mean wSBD, best at top, with the same ordering used in both panels. Methods that expose a synthetic and an annotated-real training arm appear as separate rows. Scoring is as in Figure 3c, and runs that returned no objects score 0.

**Extended Data Fig. 3.**
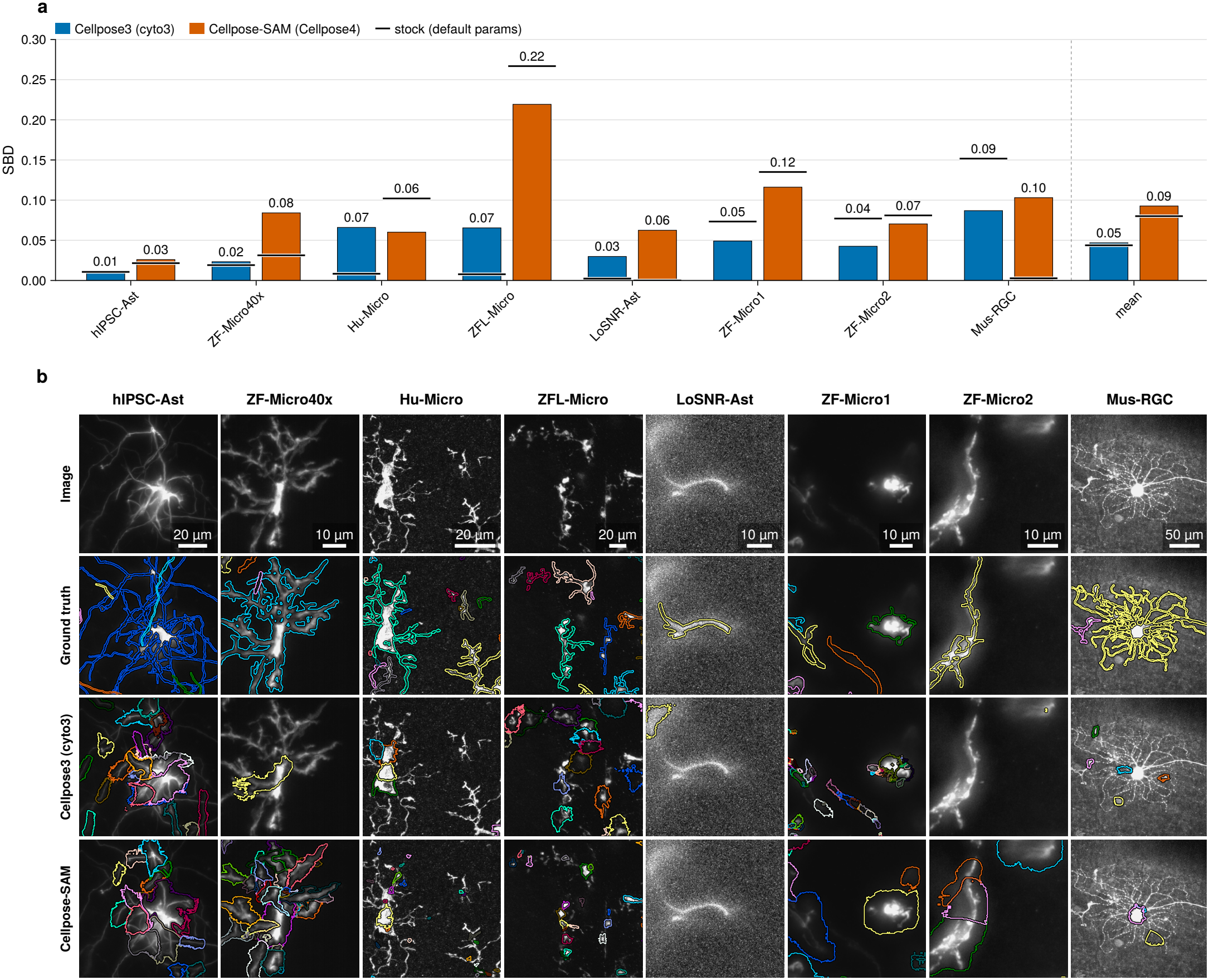
Stock Cellpose does not improve with per-volume hyperparameter tuning. For each test volume of Extended Data Table 2 (as in Figure 4 and Figure 3c), the stock Cellpose3 (cyto3) and Cellpose4 (Cellpose-SAM) models were run with a coarse-to-fine grid search over the cell-probability threshold, minimum object size, and flow parameter, keeping per volume the setting that maximizes the (unweighted) symmetric best-Dice (SBD, Eq. (4)) against that volume’s own ground truth. Neither model is fine-tuned; only inference hyperparameters are tuned. **(a)** Best-tuned SBD per volume (bars) for the two models, with each model’s stock, default-parameter score from the main benchmark (Methods; here Mus-RGC at full resolution rather than the common coarser level, as for the tuned runs) overlaid as a horizontal tick and the across-volume mean at right; a perfect segmentation scores 1. The stock configuration additionally sets the expected object diameter from the median ground-truth object, which the grid search does not vary, so on some volumes it scores above the tuned run. **(b)** The corresponding best-tuned instance masks on every test volume, drawn as per-instance outlines over the grayscale Z max-intensity projection (as in Figure 4), with the ground-truth annotation above. Outline color distinguishes instances within a panel and is not matched across panels.

**Extended Data Fig. 4.**
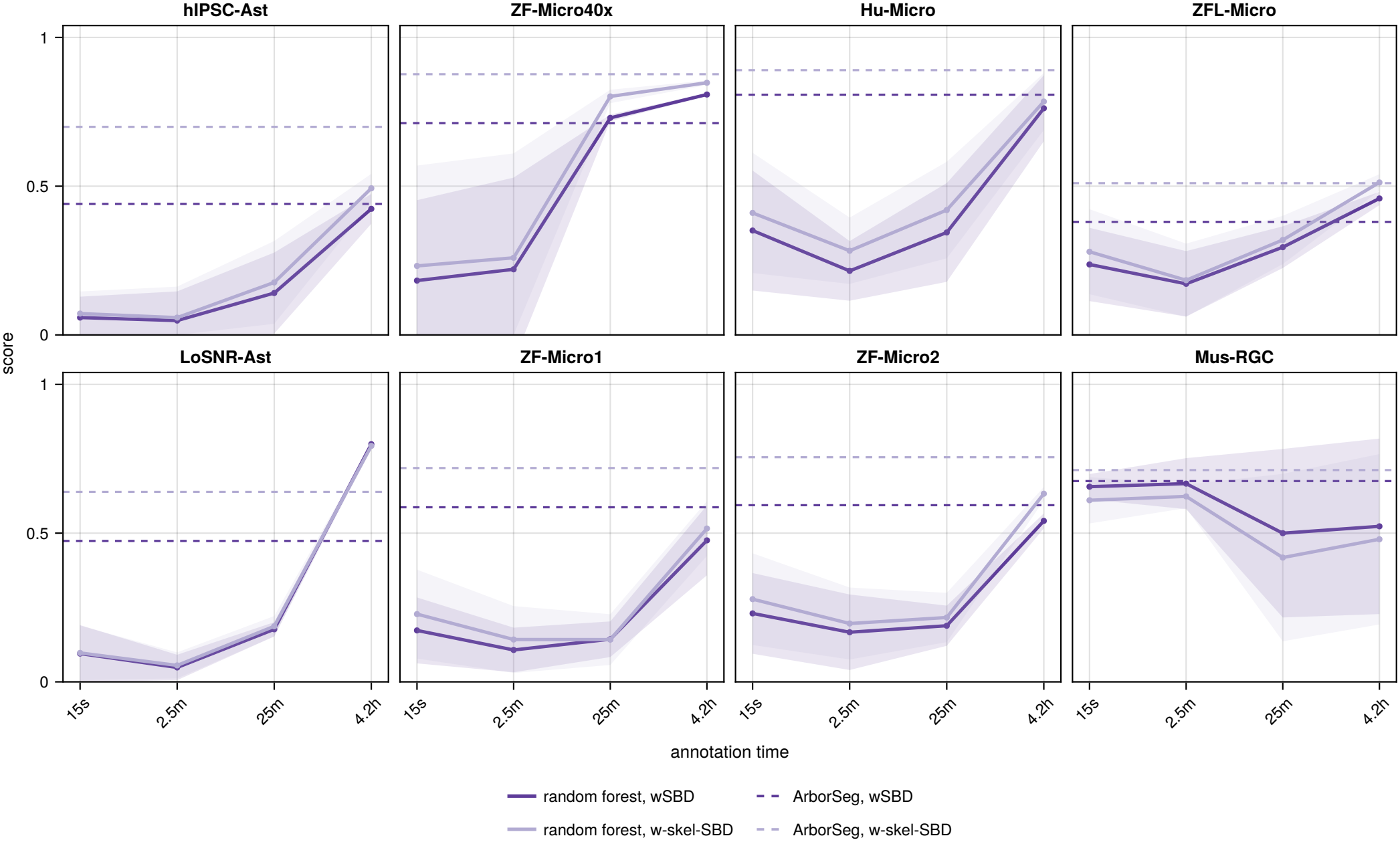
Annotation effort of the in-image random forest, per volume. Each panel is one test volume that shows the wSBD (dark purple) and w-skel-SBD (light purple) of the transductive random-forest baseline (Methods) against the hand-annotation budget. Solid lines and markers are the mean over ten random voxel draws, and bands are the standard deviation over those draws. Dashed lines are the scores of the synthetic ArborSeg model on that volume. The labeled-voxel budget (10^2^–10^5^ voxels) is expressed as annotation time, as in Figure 3e, which shows the average over volumes.

**Extended Data Fig. 5.**
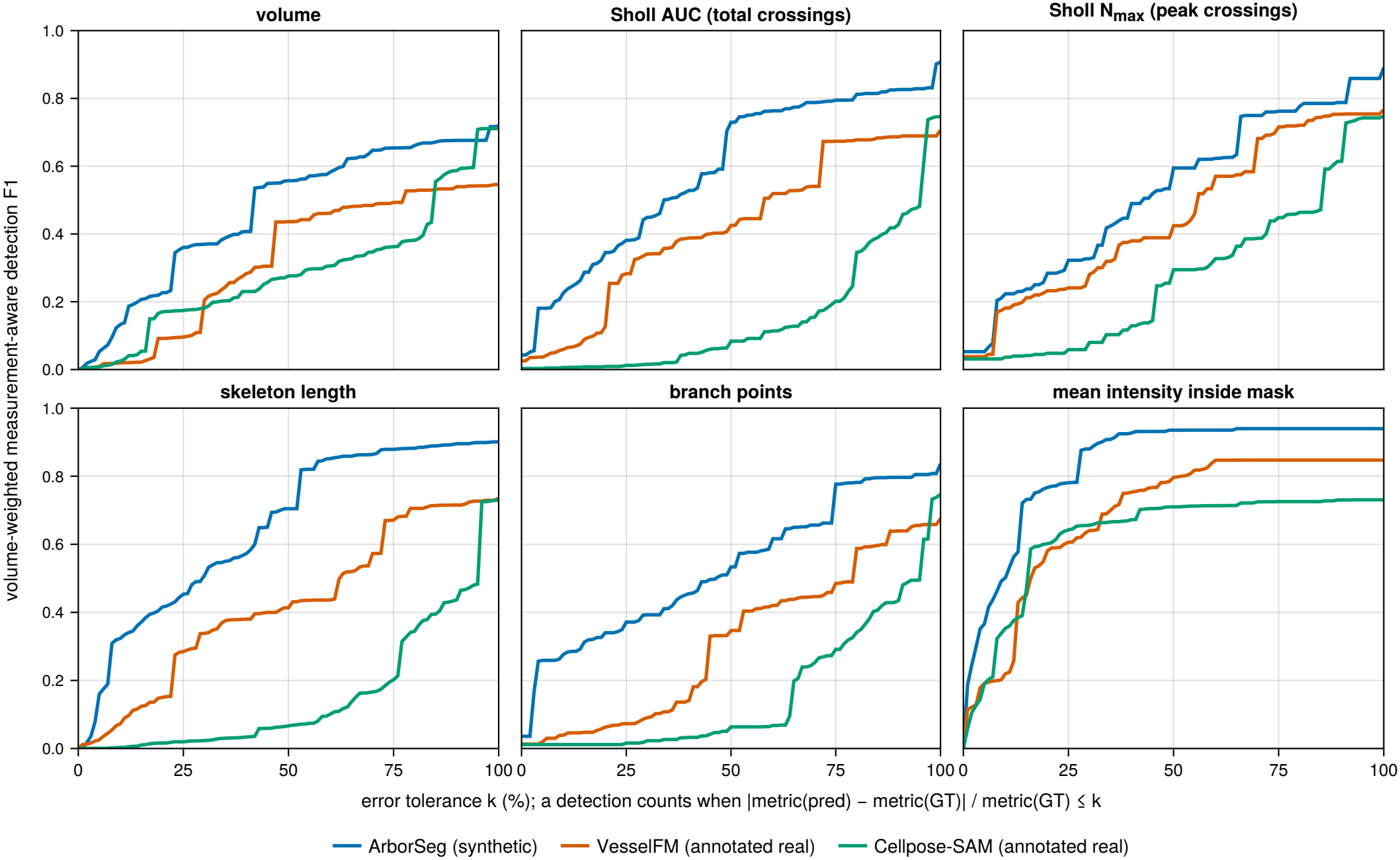
Downstream recovery as a function of error tolerance. The score of Figure 3f, which fixes the tolerance at *k* = 50%, here plotted against *k* from 0 to 100%. Each panel is one morphometric, and each curve is the mean over the eight test volumes. The curves rise toward each method’s overlap-only (*k* = *∞*) score, 0.92–0.94 for ArborSeg, 0.83–0.85 for VesselFM and 0.73–0.75 for Cellpose-SAM, which some reach only beyond the 100% shown.

**Extended Data Fig. 6.**
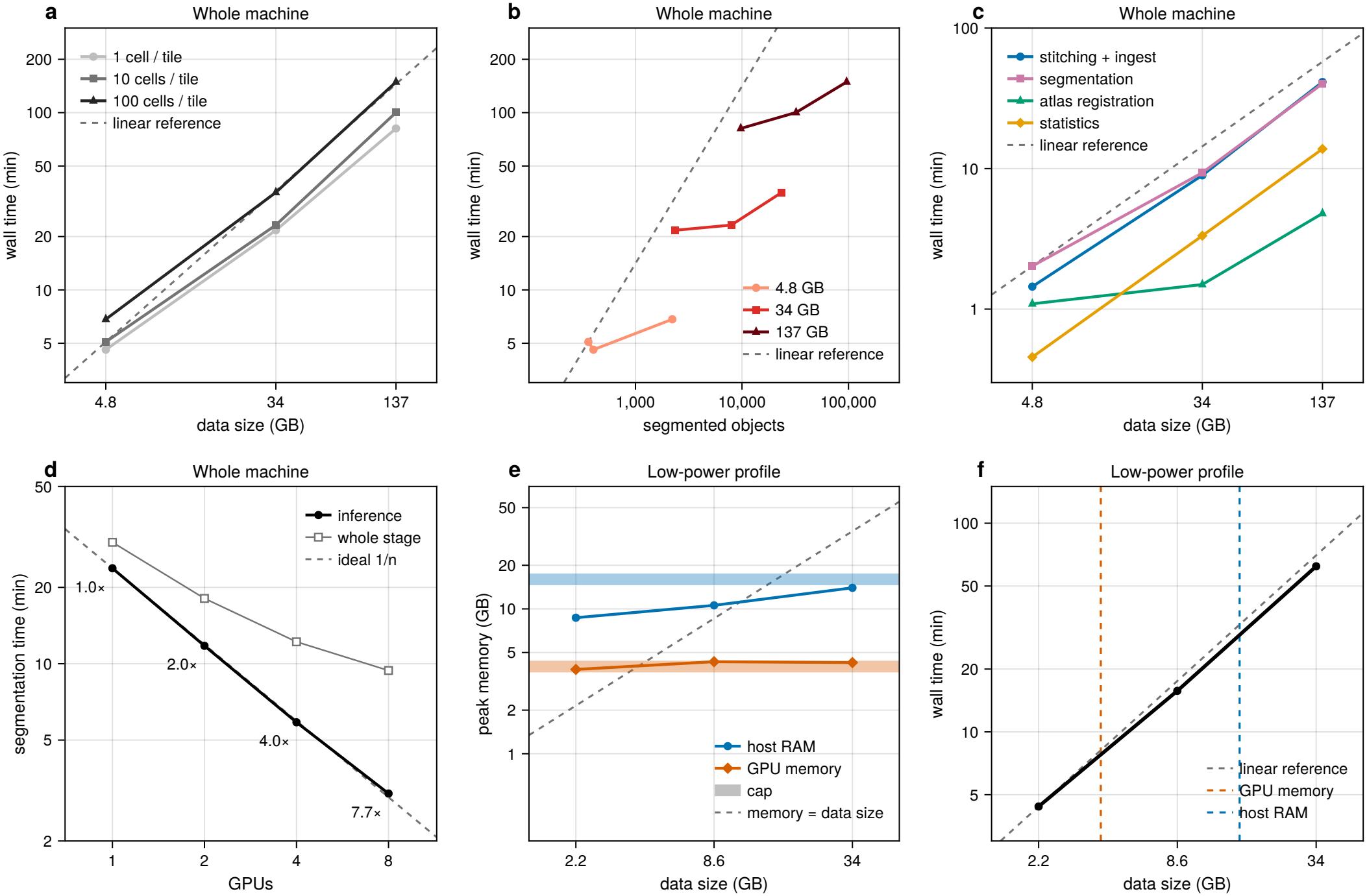
Compute-time and memory scaling of the pipeline. The full pipeline was run on synthetic grids of 256 *×* 512 *×* 512-voxel (ZYX) tiles at 1, 10 and 100 cells per tile; *N* = 36, 256 and 1024 tiles give 4.8, 34 and 137 GB. Each point is one run. **(a)** Total wall time against data size on the whole machine. **(b)** The same runs against the number of segmented objects. Within a data size, the runs differ only in cell density. **(c)** Wall time per stage at 10 cells per tile; statistics comprises the bounding-box and per-object statistics stages (Methods). **(d)** Segmentation of the 34 GB, 10-cell grid on 1 to 8 GPUs. The wall time of the segmentation stage depends also on CPU-bound label consolidation and stitching, which do not depend on the GPU count; the whole-stage time (open squares) was fitted with *T* (*n*) = *S* + *P/n* and the constant *S* subtracted to give the inference time (filled circles) labeled with its speed-up. Panels **(e,f)** use the low-power profile (16 GB of host RAM as a hard limit, 8 cores, one GPU capped at 4 GB) at 10 cells per tile. **(e)** Peak memory use. **(f)** Total wall time.

**Extended Data Fig. 7.**
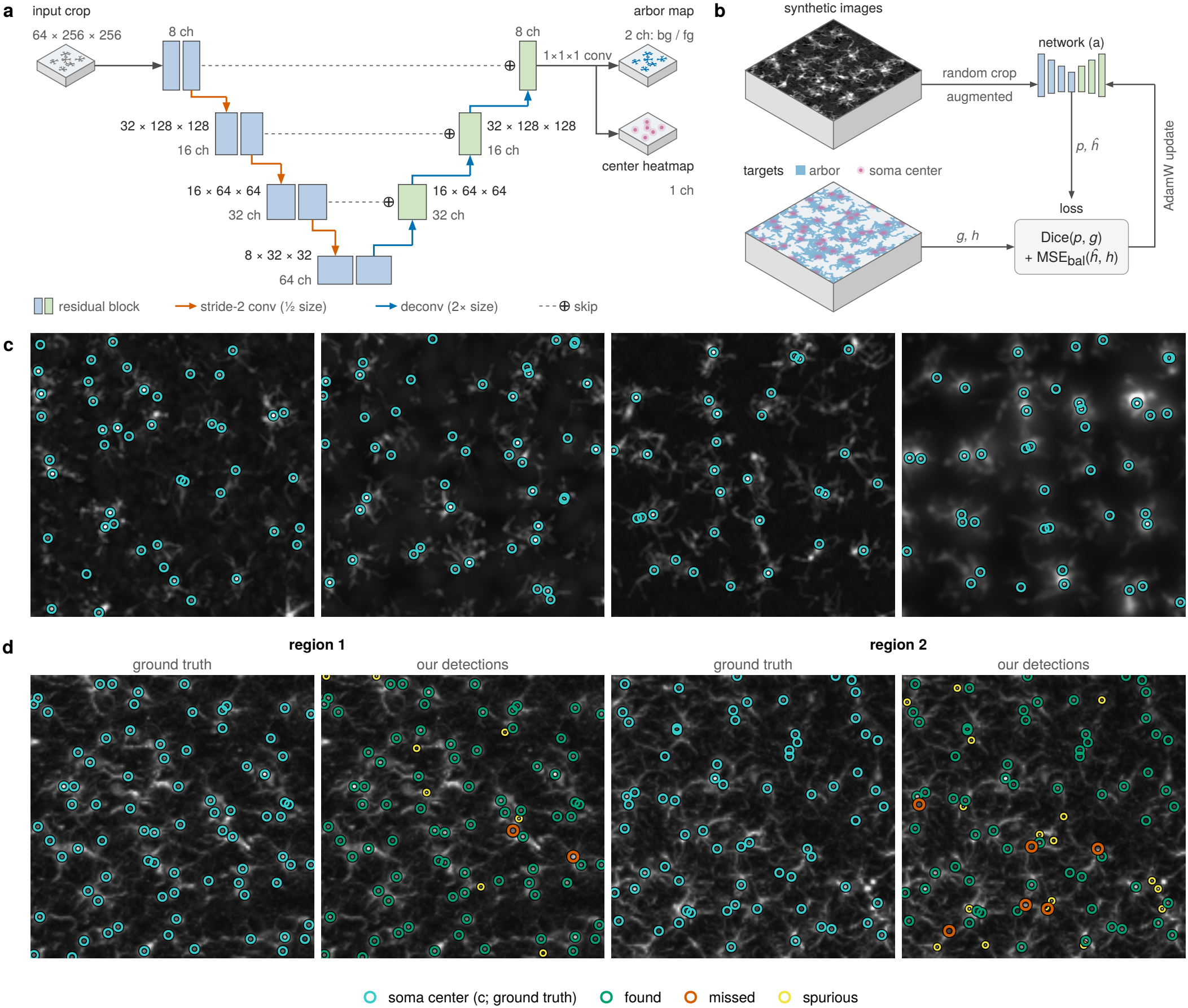
CANVAS IBA1 detection. **(a)** The detection network is the segmentation network of Figure 5b with a third, sigmoid output channel on its final 1 *×* 1 *×* 1 convolution (747,611 learnable parameters). This channel is a center heatmap whose local maxima are the detected somata. The two arbor channels are kept as an auxiliary output. **(b)** Training, as in Figure 5c. The detector is trained from scratch on 48 synthetic volumes whose cell density and anisotropy are matched to the calibration region (Methods). Its targets are the arbor foreground *g* and a heatmap *h* with a Gaussian of width *σ* = 3 voxels at each synthetic soma center. Its loss is the Dice loss on the arbor prediction *p* plus a mean squared error on the predicted heatmap *ĥ* that weights the peaks and the background equally. Shown are maximum projections of a slab of one training volume and of its targets. **(c)** Four more of the synthetic training volumes, shown as maximum projections of a slab with the synthetic soma centers in cyan. **(d)** The two reported regions. For each, the ground-truth soma centers (left, cyan) and our detections (right) are overlaid on a maximum projection of the image. Each annotated soma is circled in green if the detector found it, red if it missed it, and yellow if it was a false positive. The panels show a crop of each region, but scores use the whole region. The detector’s mean recall is 0.87 and its mean centroid-F1 is 0.83 (Figure 5f). The generalist model tends to fuse touching microglia, so the centroids of its segmentation reach a lower mean centroid-F1 of 0.70.

**Extended Data Fig. 8.**
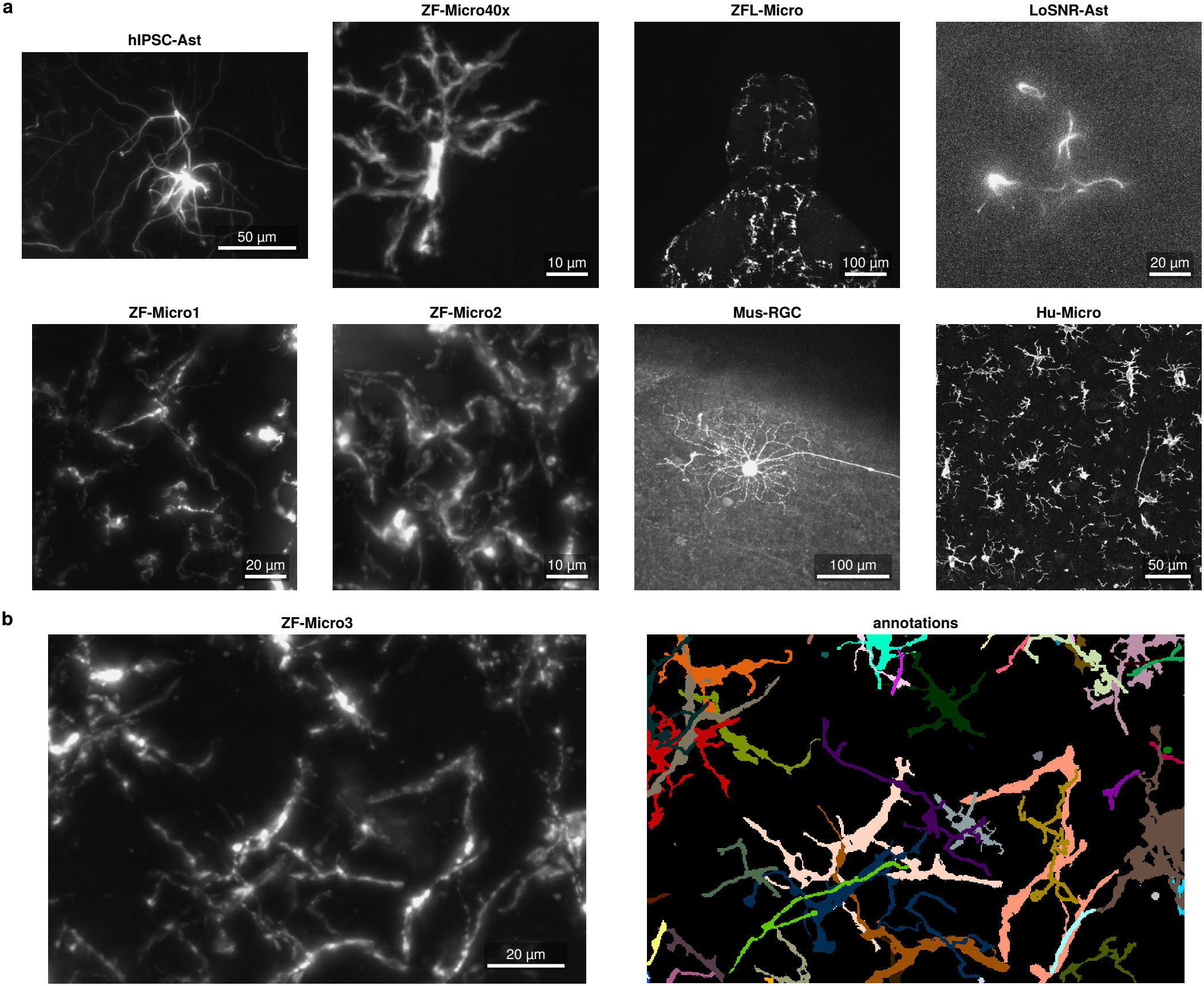
Segmentation test and validation volumes. **(a)** Z max-intensity projection of each *test* volume of Extended Data Table 2; contrast is normalized per image (1–99.5 intensity percentile). **(b)** The validation volume ZF-Micro3, which is excluded from both training and testing and used only for checkpoint selection: Z max-intensity projection of the image (left) and the corresponding human-driven instance annotations, one color per cell (right).

**Extended Data Table 1.** Benchmark means under weighted, unweighted and detection scores. Mean over the eight test volumes for each benchmarked method. The weighted scores of the main text (wSBD, w-skel-SBD) are shown with their unweighted counterparts (SBD, skel-SBD), the Matthews correlation coefficient (MCC) and two detection scores (Methods). *F*_1_^IoU^ is the counting *F*_1_ at an intersection-over-union threshold of 0.5, and *F*_1_^cen^ is the centroid *F*_1_ at a 5 µm matching tolerance. Rows are ordered by mean wSBD, as in Extended Data Fig. 2. Runs that returned no objects score 0.

| Method | wSBD | SBD | w-skel-SBD | skel-SBD | MCC | *F*<sub>1</sub><sup>IoU</sup> | *F*<sub>1</sub><sup>cen</sup> |
|---|---|---|---|---|---|---|---|
| ArborSeg (synthetic) | 0.58 | 0.39 | 0.73 | 0.51 | 0.63 | 0.26 | 0.61 |
| ArborSeg (annotated real) | 0.47 | 0.34 | 0.57 | 0.41 | 0.58 | 0.25 | 0.50 |
| VesselFM (annotated real) | 0.42 | 0.28 | 0.54 | 0.39 | 0.53 | 0.17 | 0.48 |
| CellSeg3D | 0.28 | 0.16 | 0.25 | 0.19 | 0.44 | 0.08 | 0.24 |
| VesselFM (zero-shot) | 0.26 | 0.13 | 0.27 | 0.18 | 0.35 | 0.09 | 0.19 |
| Algorithmic | 0.25 | 0.14 | 0.23 | 0.19 | 0.34 | 0.00 | 0.23 |
| Cellpose-SAM (annotated real) | 0.24 | 0.14 | 0.21 | 0.15 | 0.47 | 0.03 | 0.17 |
| Cellpose-SAM (synthetic) | 0.17 | 0.13 | 0.15 | 0.14 | 0.42 | 0.02 | 0.16 |
| VesselFM (synthetic) | 0.16 | 0.14 | 0.17 | 0.17 | 0.28 | 0.02 | 0.21 |
| micro-SAM 2 | 0.16 | 0.10 | 0.13 | 0.10 | 0.26 | 0.00 | 0.13 |
| Omnipose | 0.15 | 0.09 | 0.12 | 0.09 | 0.44 | 0.01 | 0.14 |
| Cellpose-SAM (zero-shot) | 0.14 | 0.08 | 0.09 | 0.08 | 0.32 | 0.01 | 0.12 |
| Basic | 0.14 | 0.10 | 0.19 | 0.16 | 0.27 | 0.00 | 0.25 |
| Cellpose3 | 0.11 | 0.05 | 0.06 | 0.04 | 0.34 | 0.00 | 0.06 |
| StarDist-2D | 0.08 | 0.04 | 0.07 | 0.04 | 0.33 | 0.00 | 0.09 |
| StarDist-3D | 0.05 | 0.05 | 0.03 | 0.03 | 0.16 | 0.00 | 0.09 |

**Extended Data Table 2.**
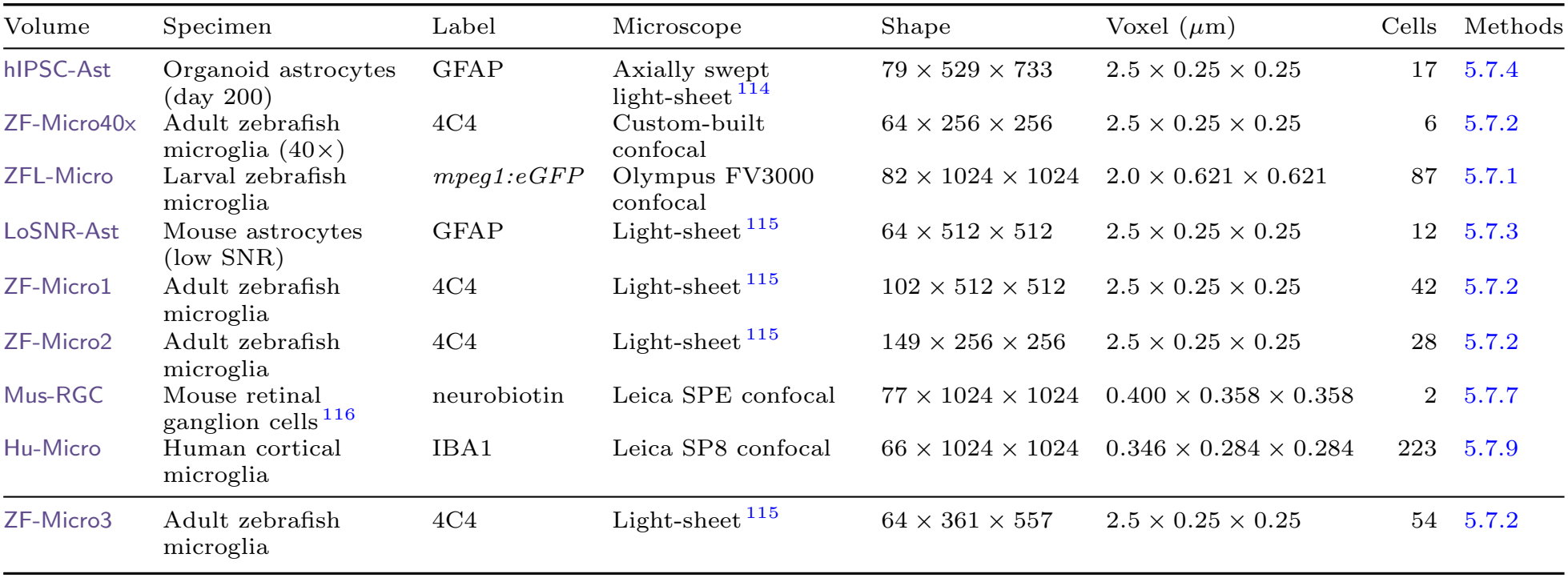
Test and validation volumes. The first eight rows are the test volumes; the final row, ZF-Micro3, is the validation volume, used only for checkpoint selection. Label: the fluorescent marker imaged. Shape and voxel size are ZYX; cells is the number of annotated objects. Both light-sheet microscopes use a 0.7-NA multi-immersion objective (Special Optics 54-12-8). Methods refers to the subsection describing the volume’s preparation and imaging.

| Volume | Specimen | Label | Microscope | Shape | Voxel (μm) | Cells | Methods |
|---|---|---|---|---|---|---|---|
| hIPSC-Ast | Organoid astrocytes (day 200) | GFAP | Axially swept light-sheet<sup>114</sup> | 79 × 529 × 733 | 2.5 × 0.25 × 0.25 | 17 | 5.7.4 |
| ZF-Micro40x | Adult zebrafish microglia (40×) | 4C4 | Custom-built confocal | 64 × 256 × 256 | 2.5 × 0.25 × 0.25 | 6 | 5.7.2 |
| ZFL-Micro | Larval zebrafish microglia | *mpeg1:eGFP* | Olympus FV3000 confocal | 82 × 1024 × 1024 | 2.0 × 0.621 × 0.621 | 87 | 5.7.1 |
| LoSNR-Ast | Mouse astrocytes (low SNR) | GFAP | Light-sheet<sup>115</sup> | 64 × 512 × 512 | 2.5 × 0.25 × 0.25 | 12 | 5.7.3 |
| ZF-Micro1 | Adult zebrafish microglia | 4C4 | Light-sheet<sup>115</sup> | 102 × 512 × 512 | 2.5 × 0.25 × 0.25 | 42 | 5.7.2 |
| ZF-Micro2 | Adult zebrafish microglia | 4C4 | Light-sheet<sup>115</sup> | 149 × 256 × 256 | 2.5 × 0.25 × 0.25 | 28 | 5.7.2 |
| Mus-RGC | Mouse retinal ganglion cells<sup>116</sup> | neurobiotin | Leica SPE confocal | 77 × 1024 × 1024 | 0.400 × 0.358 × 0.358 | 2 | 5.7.7 |
| Hu-Micro | Human cortical microglia | IBA1 | Leica SP8 confocal | 66 × 1024 × 1024 | 0.346 × 0.284 × 0.284 | 223 | 5.7.9 |
| ZF-Micro3 | Adult zebrafish microglia | 4C4 | Light-sheet<sup>115</sup> | 64 × 361 × 557 | 2.5 × 0.25 × 0.25 | 54 | 5.7.2 |

**Extended Data Table 3.**
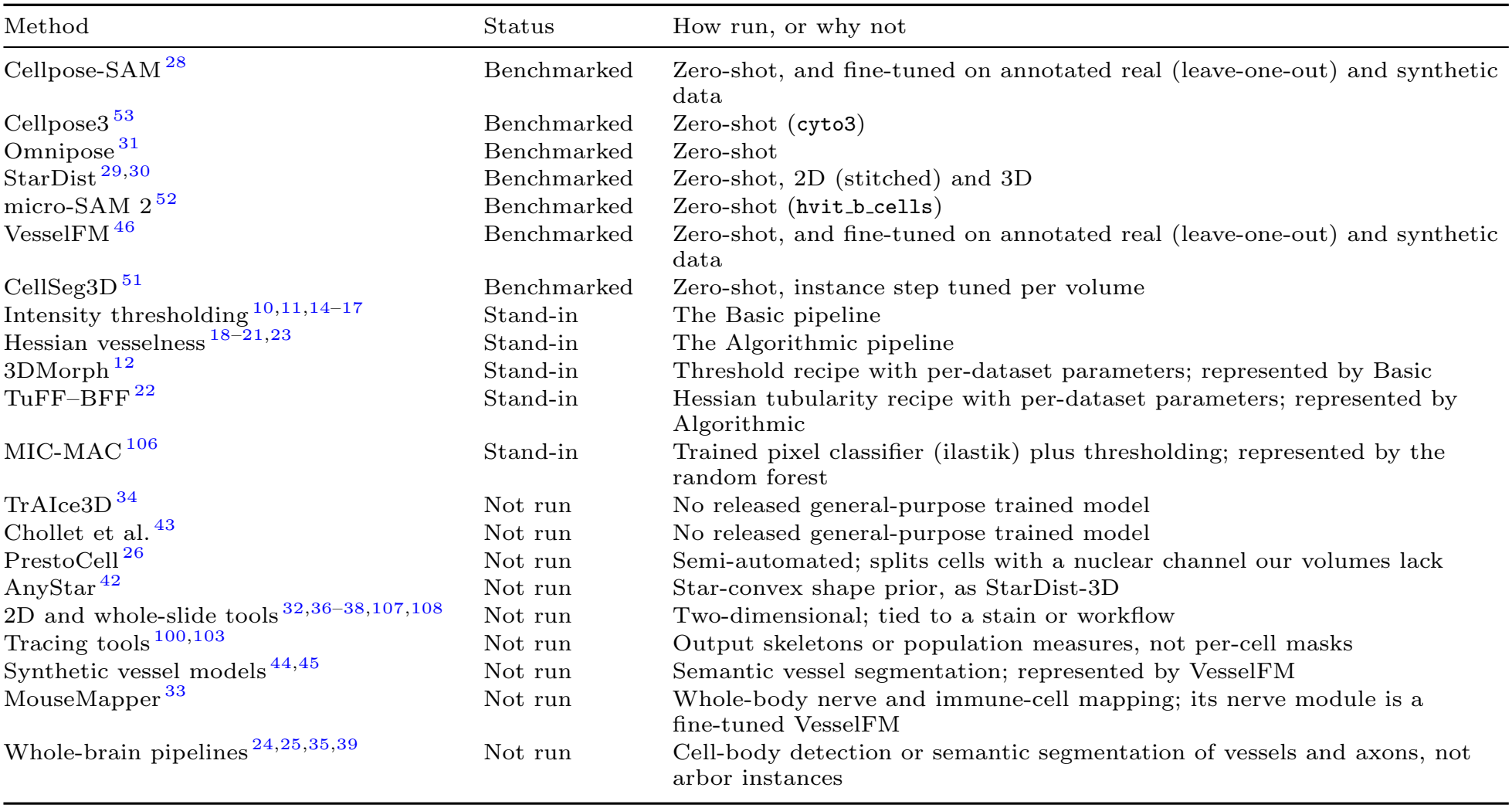
Benchmark coverage. *Benchmarked* methods are run on all eight test volumes (Methods). The rest are either represented by a benchmarked stand-in or excluded for the reason given; the grouping follows ‘Methods not benchmarked’.

## 5 Supplementary Methods

### 5.1 Simulator Parameters

Supplementary Table 1 lists the tunable parameters of the simulator (Methods) together with the value or sampling range used to produce the 48-volume training set. Parameters given as an interval are sampled independently per image (uniformly, except the lateral magnification, which is sampled log-uniformly); the remainder are fixed for the whole batch. Lengths and radii are expressed in the simulator’s native render units; each cell’s final physical size is set by the sampled magnification and axial anisotropy. These values correspond one-to-one with the BatchConfig fields of the released SyntheticArborealImages.jl package. Rows marked *†* are parameters the simulator supports but which were not used to build this training set.

**Supplementary Table 1:**
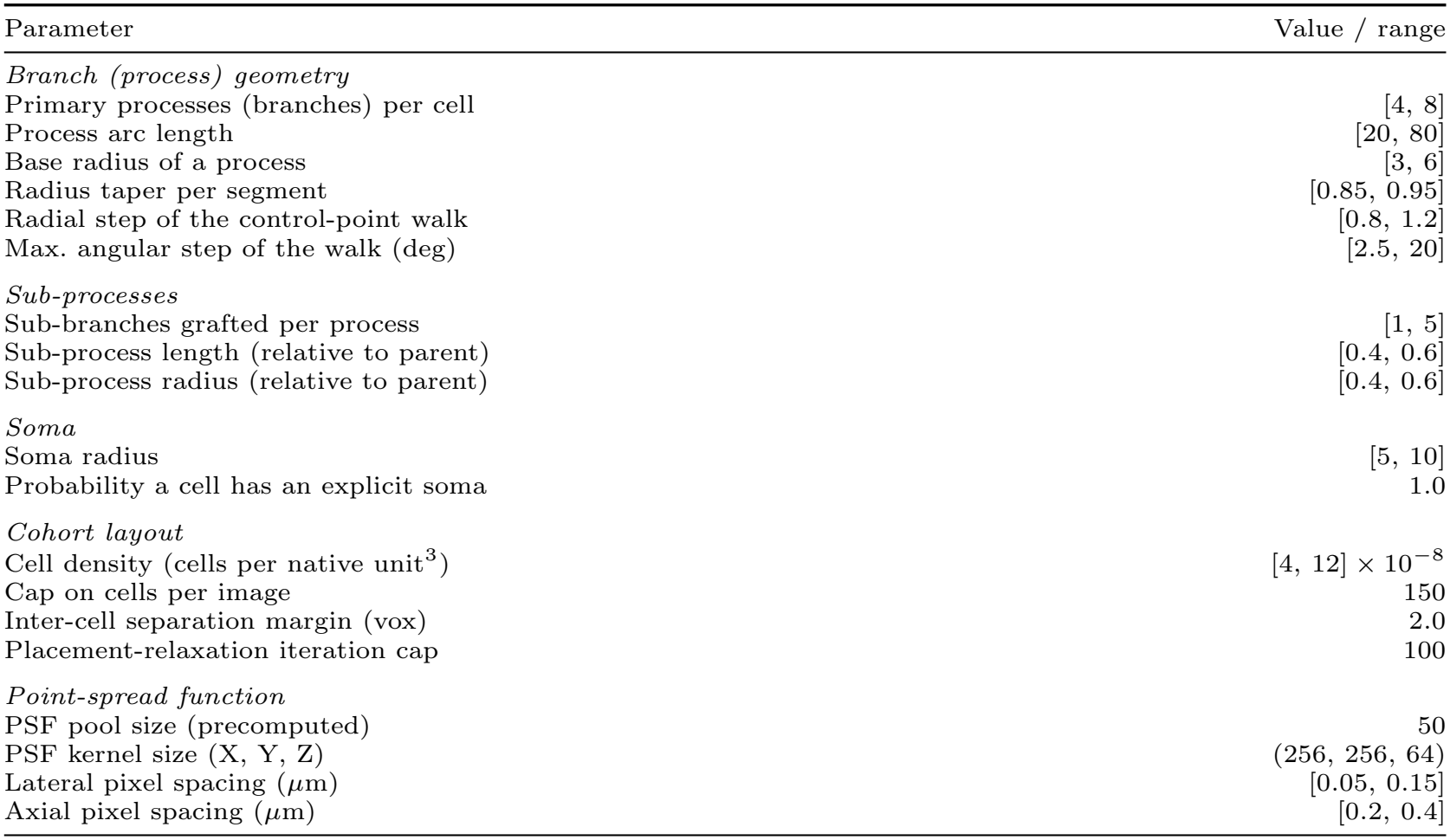
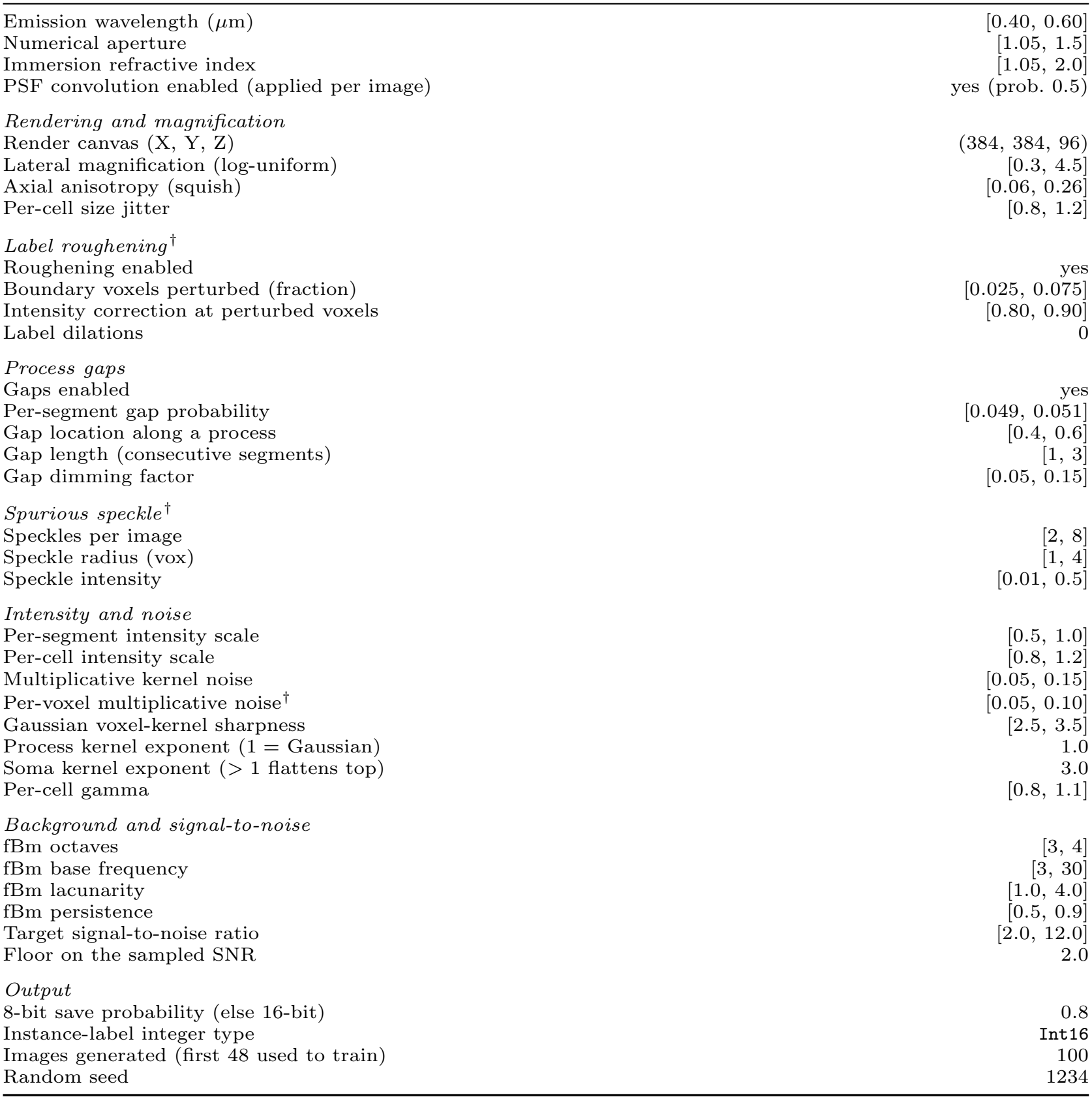
Simulator parameters and their sampled ranges or fixed values.

| Parameter | Value / range |
|---|---|
| *Branch (process) geometry* |  |
| Primary processes (branches) per cell | [4, 8] |
| Process arc length | [20, 80] |
| Base radius of a process | [3, 6] |
| Radius taper per segment | [0.85, 0.95] |
| Radial step of the control-point walk | [0.8, 1.2] |
| Max. angular step of the walk (deg) | [2.5, 20] |
| *Sub-processes* |  |
| Sub-branches grafted per process | [1, 5] |
| Sub-process length (relative to parent) | [0.4, 0.6] |
| Sub-process radius (relative to parent) | [0.4, 0.6] |
| *Soma* |  |
| Soma radius | [5, 10] |
| Probability a cell has an explicit soma | 1.0 |
| *Cohort layout* |  |
| Cell density (cells per native unit<sup>3</sup>) | [4, 12] × 10<sup>−8</sup> |
| Cap on cells per image | 150 |
| Inter-cell separation margin (vox) | 2.0 |
| Placement-relaxation iteration cap | 100 |
| *Point-spread function* |  |
| PSF pool size (precomputed) | 50 |
| PSF kernel size (X, Y, Z) | (256, 256, 64) |
| Lateral pixel spacing (µm) | [0.05, 0.15] |
| Axial pixel spacing (µm) | [0.2, 0.4] |
| Emission wavelength (µm) | [0.40, 0.60] |
| Numerical aperture | [1.05, 1.5] |
| Immersion refractive index | [1.05, 2.0] |
| PSF convolution enabled (applied per image) | yes (prob. 0.5) |
| *Rendering and magnification* |  |
| Render canvas (X, Y, Z) | (384, 384, 96) |
| Lateral magnification (log-uniform) | [0.3, 4.5] |
| Axial anisotropy (squish) | [0.06, 0.26] |
| Per-cell size jitter | [0.8, 1.2] |
| *Label roughening*<sup>†</sup> |  |
| Roughening enabled | yes |
| Boundary voxels perturbed (fraction) | [0.025, 0.075] |
| Intensity correction at perturbed voxels | [0.80, 0.90] |
| Label dilations | 0 |
| *Process gaps* |  |
| Gaps enabled | yes |
| Per-segment gap probability | [0.049, 0.051] |
| Gap location along a process | [0.4, 0.6] |
| Gap length (consecutive segments) | [1, 3] |
| Gap dimming factor | [0.05, 0.15] |
| *Spurious speckle*<sup>†</sup> |  |
| Speckles per image | [2, 8] |
| Speckle radius (vox) | [1, 4] |
| Speckle intensity | [0.01, 0.5] |
| *Intensity and noise* |  |
| Per-segment intensity scale | [0.5, 1.0] |
| Per-cell intensity scale | [0.8, 1.2] |
| Multiplicative kernel noise | [0.05, 0.15] |
| Per-voxel multiplicative noise<sup>†</sup> | [0.05, 0.10] |
| Gaussian voxel-kernel sharpness | [2.5, 3.5] |
| Process kernel exponent (1 = Gaussian) | 1.0 |
| Soma kernel exponent (> 1 flattens top) | 3.0 |
| Per-cell gamma | [0.8, 1.1] |
| *Background and signal-to-noise* |  |
| fBm octaves | [3, 4] |
| fBm base frequency | [3, 30] |
| fBm lacunarity | [1.0, 4.0] |
| fBm persistence | [0.5, 0.9] |
| Target signal-to-noise ratio | [2.0, 12.0] |
| Floor on the sampled SNR | 2.0 |
| *Output* |  |
| 8-bit save probability (else 16-bit) | 0.8 |
| Instance-label integer type | Int16 |
| Images generated (first 48 used to train) | 100 |
| Random seed | 1234 |

### 5.2 Model Training Details

Supplementary Table 2 lists the full training configuration of the generalist model, i.e. ArborSeg’s synthetic arm in the benchmark of Figure 3c. It is trained on the first 48 synthetic volumes, and each epoch passes over them 12 times. Each time a volume is loaded, four crops are cut from it. Each crop is centered on a randomly chosen foreground voxel with probability 3*/*4 and on a randomly chosen background voxel otherwise. An epoch is therefore 576 volume loads and 2,304 crops. Each optimization step uses 64 crops, from two volumes on each of eight GPUs, so an epoch is 36 steps. Every configuration of the sweep (Extended Data Fig. 1) also makes 576 volume loads per epoch, passing over its training volumes as many times as needed.

The annotated-real leave-one-out arm passes over its 7 training volumes 100 times per epoch, for 700 volume loads, 2,800 crops and 44 steps. It otherwise uses the same crop size, effective batch, epoch cap, early stopping and checkpoint selection. At their selected checkpoints, the synthetic model had taken 720 optimization steps (epoch 19) and the eight real folds had taken 484 to 880 (median 660).

**Supplementary Table 2:** ArborSeg segmentation-model training hyperparameters.

| Setting | Value |
|---|---|
| *Architecture (SegResNet, MONAI)* |  |
| Backbone | 3D SegResNet (U-Net family) |
| Learnable parameters | ∼0.75M |
| Input / output channels | 1 / 2 (background, foreground) |
| Initial filters | 8 |
| Down / up blocks | (2, 2, 2, 2) / (1, 1, 1) |
| Normalization | group norm (8 groups) |
| Dropout | 0.2 |
| Upsampling | transposed convolution |
| *Loss* |  |
| Loss | Tversky, *α* = *β* = 0.5 (Dice) |
| Background in loss | excluded |
| *Optimizer and schedule* |  |
| Optimizer | AdamW |
| Learning rate / weight decay | 10<sup>−3</sup> / 10<sup>−5</sup> (LR constant throughout) |
| Max. epochs (cap) | 50 |
| Early stopping | patience 5 (on ZF-Micro3 Dice) |
| Precision | bf16 mixed |
| Gradient clipping (*L*<sub>2</sub> norm) | 1.0 |
| Random seed | 42 |
| *Crops and sampling* |  |
| Intensity normalization | min–max to [0, 1] |
| Training ROI (Z, Y, X) | (64, 256, 256) |
| Crops per volume load | 4 |
| probability a crop is foreground-centered | 3/4 |
| Passes over the training set per epoch | 12 |
| Volume loads / crops / steps per epoch | 576 / 2,304 / 36 |
| *Augmentations (MONAI, per crop)* |  |
| 3D elastic deformation | *p* = 0.3 |
| Flip (each of 3 axes) | *p* = 0.5 |
| Rotate 90° (in-plane) | *p* = 0.5 |
| Zoom [0.9, 1.1] | *p* = 0.5 |
| Bias field | *p* = 0.3 |
| Scale intensity (±0.3) | *p* = 0.5 |
| Shift intensity (±0.1) | *p* = 0.5 |
| Adjust contrast (*γ* ∈ [0.7, 1.5]) | *p* = 0.3 |
| Histogram shift | *p* = 0.3 |
| Gaussian noise (std 0.05) | *p* = 0.2 |
| Coarse dropout (20 holes, 8<sup>3</sup>) | *p* = 0.1 |
| *Distributed training and selection* |  |
| Hardware | 8× NVIDIA RTX A6000 (DDP) |
| Effective batch | 64 crops / step |
| per GPU: 2 volumes × 4 crops |  |
| Checkpoint selection | offline argmax wSBD on ZF-Micro3 |
| Selected checkpoint | epoch 19 (run ∼53 min wall-clock) |
| *Inference* |  |
| Sliding-window ROI (Z, Y, X) | (64, 256, 256) |
| Sliding-window overlap | 25% |
| Output | semantic fg/bg → instance pipeline |

### 5.3 Stock Cellpose Hyperparameter Ablation

We asked whether stock Cellpose’s benchmark performance could be improved by choosing different inference parameters. The grid search of Extended Data Fig. 3 varies the cell-probability threshold, the minimum object size, and the flow parameter (`flow_threshold` for Cellpose3, `flow3D_smooth` for Cellpose4), running each model at its volume’s own axial anisotropy.

We find that tuning gives mean SBD 0.05 against 0.04 for Cellpose3 and 0.09 against 0.08 for Cellpose-SAM. This ablation scores Mus-RGC at full resolution, so its stock means differ slightly from Extended Data Table 1, which uses the common coarser level.

### 5.4 Weighted versus Unweighted Benchmark Scores

The headline metric of the main text, wSBD, weights each object by its size (Methods, Eq. (5)); the weighting is our own modification of SBD, so Extended Data Table 1 repeats the benchmark of Figure 3c under weighted, unweighted, voxel-level and detection scores alike. ArborSeg’s synthetic-only model ranks first on all seven columns, and ranking of the top three methods does not change. The margin is smaller unweighted, +0.05 SBD over the next-best model against +0.11 wSBD. The size weighting has the largest effect on the Mus-RGC volume, which contains two very large cells, note that it raises the scores of most methods there. Values are means over the eight test volumes computed exactly as Extended Data Fig. 2 computes them, including the common coarser pyramid level for Mus-RGC.

### 5.5 Additional Benchmark Tables

Supplementary Tables 3–5 give the per-volume object counts behind the scores of Figure 3c, the effect of the ZF-Micro40x minimum object size, and the per-volume CellSeg3D instance parameters referred to in Methods.

**Supplementary Table 3.** Predicted object counts per volume. Number of instances each benchmarked method returned on each test volume, against the annotated counts of Extended Data Table 2 (*Ground truth* row). Counts are whole-volume and are taken after the instance post-processing each method receives in Figure 3c (Methods), so they are the counts the reported scores are computed from; on Mus-RGC every method is counted at the common coarser pyramid level, as in Extended Data Fig. 2. Rows are ordered by mean wSBD, as in Extended Data Table 1. On Mus-RGC ArborSeg divides the two annotated neurons into eleven components; the extra pieces are small next to the recovered arbors, so its size-weighted score on that volume stays high. Ann. real: trained or fine-tuned on annotated real data.

| Method | hIPSC-Ast | ZF-Micro40x | Hu-Micro | ZFL-Micro | LoSNR-Ast | ZF-Micro1 | ZF-Micro2 | Mus-RGC | Total |
|---|---|---|---|---|---|---|---|---|---|
| Ground truth | 17 | 6 | 223 | 87 | 12 | 42 | 28 | 2 | 417 |
| ArborSeg (synthetic) | 33 | 4 | 183 | 107 | 12 | 47 | 28 | 11 | 425 |
| ArborSeg (ann. real) | 52 | 6 | 176 | 116 | 6 | 46 | 29 | 9 | 440 |
| VesselFM (ann. real) | 42 | 8 | 164 | 75 | 3 | 40 | 22 | 28 | 382 |
| CellSeg3D | 46 | 14 | 283 | 262 | 18 | 297 | 84 | 8 | 1012 |
| VesselFM (zero-shot) | 30 | 128 | 190 | 481 | 55 | 51 | 28 | 31 | 994 |
| Algorithmic | 99 | 656 | 3 | 160 | 200 | 53 | 36 | 1 | 1208 |
| Cellpose-SAM (ann. real) | 33 | 13 | 450 | 188 | 0 | 66 | 75 | 18 | 843 |
| Cellpose-SAM (synthetic) | 50 | 30 | 628 | 195 | 0 | 48 | 45 | 6 | 1002 |
| VesselFM (synthetic) | 41 | 45 | 299 | 162 | 7 | 46 | 34 | 2 | 636 |
| micro-SAM 2 | 5 | 2 | 222 | 81 | 2 | 22 | 21 | 16 | 371 |
| Omnipose | 49 | 41 | 1193 | 228 | 5 | 150 | 132 | 120 | 1918 |
| Cellpose-SAM (zero-shot) | 70 | 29 | 601 | 95 | 0 | 93 | 95 | 13 | 996 |
| Basic | 70 | 12 | 123 | 102 | 1 | 44 | 20 | 1 | 373 |
| Cellpose3 | 1467 | 161 | 23295 | 7920 | 2605 | 286 | 147 | 1 | 35882 |
| StarDist-2D | 219 | 126 | 2375 | 1400 | 58 | 356 | 274 | 52 | 4860 |
| StarDist-3D | 37 | 23 | 266 | 615 | 21 | 64 | 54 | 60 | 1140 |

**Supplementary Table 4.** Effect of the ZF-Micro40x minimum object size. Every method scored on ZF-Micro40x under the minimum object size used in Figure 3c (32 voxels) and under the 512 applied to every other volume, with everything else held fixed (Methods). Rows are the seven methods whose instances come from ArborSeg’s post-processing and that the threshold can therefore reach; the instance-native methods (the Cellpose family, StarDist, Omnipose, micro-SAM 2, and CellSeg3D) are scored on their own instances. Rows are ordered by wSBD at 32. *Objects* is the number of predicted instances surviving each threshold, against six annotated cells.

|  | wSBD |  | w-skel-SBD |  | SBD |  | Objects |  |
| Method | 32 | 512 | 32 | 512 | 32 | 512 | 32 | 512 |
|---|---|---|---|---|---|---|---|---|
| VesselFM (annotated real) | 0.72 | 0.70 | 0.89 | 0.86 | 0.36 | 0.24 | 8 | 2 |
| ArborSeg (synthetic) | 0.71 | 0.71 | 0.88 | 0.87 | 0.46 | 0.37 | 4 | 3 |
| ArborSeg (annotated real) | 0.59 | 0.59 | 0.69 | 0.69 | 0.45 | 0.34 | 6 | 4 |
| VesselFM (zero-shot) | 0.55 | 0.58 | 0.50 | 0.80 | 0.02 | 0.30 | 128 | 3 |
| Basic | 0.47 | 0.47 | 0.63 | 0.62 | 0.23 | 0.33 | 12 | 4 |
| Algorithmic | 0.43 | 0.65 | 0.17 | 0.68 | 0.00 | 0.46 | 656 | 5 |
| VesselFM (synthetic) | 0.10 | 0.12 | 0.09 | 0.11 | 0.04 | 0.12 | 45 | 8 |

**Supplementary Table 5.**
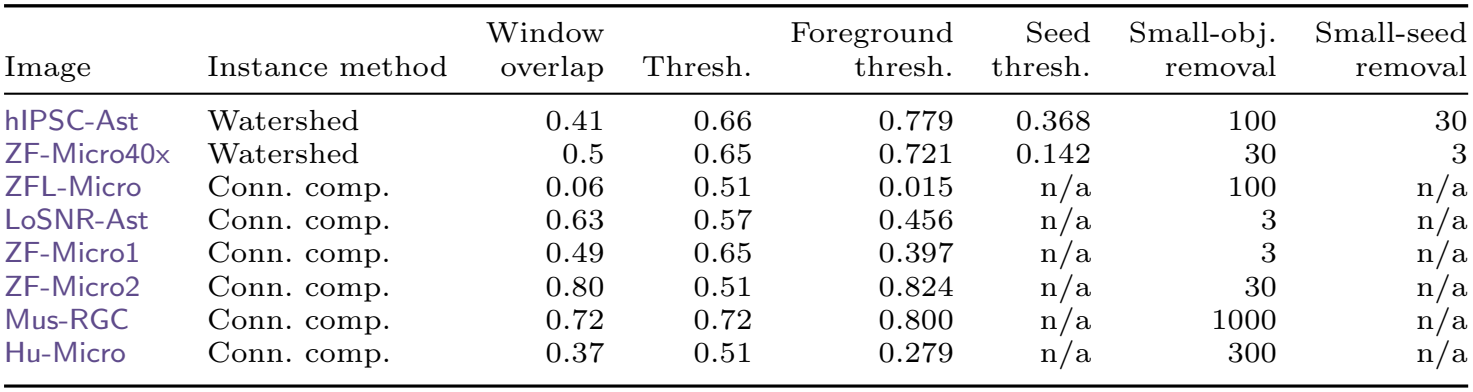
CellSeg3D per-volume parameters. Every volume was segmented with the self-supervised WNet3D model of CellSeg3D ^51^ applied zero-shot from its released checkpoint. Each run comprises sliding-window WNet3D inference at the listed *window overlap*, a *thresholding* step that zeros every voxel of the output map below the given value, and one of CellSeg3D’s built-in instance methods applied to the thresholded map: *Conn. comp.* (connected components: threshold at the foreground value, label connected components, remove objects below the small-object size) or *Watershed* (seed at the seed threshold, flood within the foreground mask, removing seeds and objects below the small-seed and small-object sizes). Thresholds are on the WNet3D output in [0, 1]; small-object and small-seed removals are in voxels. These instance-step parameters were tuned per volume against that volume’s own ground truth, a setting favorable to the method. Mus-RGC is the level-1 evaluation (Methods). *n/a*: not a parameter of connected-components segmentation.

| Image | Instance method | Window overlap | Thresh. | Foreground thresh. | Seed thresh. | Small-obj. removal | Small-seed removal |
|---|---|---|---|---|---|---|---|
| hIPSC-Ast | Watershed | 0.41 | 0.66 | 0.779 | 0.368 | 100 | 30 |
| ZF-Micro40x | Watershed | 0.5 | 0.65 | 0.721 | 0.142 | 30 | 3 |
| ZFL-Micro | Conn. comp. | 0.06 | 0.51 | 0.015 | n/a | 100 | n/a |
| LoSNR-Ast | Conn. comp. | 0.63 | 0.57 | 0.456 | n/a | 3 | n/a |
| ZF-Micro1 | Conn. comp. | 0.49 | 0.65 | 0.397 | n/a | 3 | n/a |
| ZF-Micro2 | Conn. comp. | 0.80 | 0.51 | 0.824 | n/a | 30 | n/a |
| Mus-RGC | Conn. comp. | 0.72 | 0.72 | 0.800 | n/a | 1000 | n/a |
| Hu-Micro | Conn. comp. | 0.37 | 0.51 | 0.279 | n/a | 300 | n/a |

### 5.6 Pipeline Compute-time Scaling

To measure how the pipeline’s wall time and memory grow with the data, we ran it end to end on synthetic tile grids (Extended Data Fig. 6). Each grid is *N* = *m*^2^ tiles of 16-bit *ZYX* = 256 × 512 × 512 voxels (134 MB each) produced by the simulator. Tiles are blended with their neighbors along a 32-pixel shared border to mimic real overlap during tiled image acquisition. Grids of *N* = 36, 256 and 1024 tiles give 4.8, 34 and 137 GB of input, at nominal densities of 1, 10 and 100 cells per tile (∼ 10^1^–10^5^ cells in total). Every run executes the full workflow of Fig. 5a: stitching and OME-Zarr ingest, segmentation with the ArborSeg generalist model, deformable registration of the adult zebrafish brain atlas, and computation of per-object statistics.

Since the data grid is stitched into a square with objects distributed uniformly, the atlas registration terminates in a low-quality local minimum. It nevertheless faithfully represents the scaling behavior since the computation happens at the atlas’s resolution level. In real applications, objects outside the atlas are discarded but we skip this filtering step here so it does not influence the per-object statistics stage.

We run three experiments on a machine with 8 × NVIDIA RTX A6000 with 48 GB each, two 24-core Intel Xeon Gold 6248R processors and 768 GB of host RAM. The first experiment is the full pipeline run described above with all available compute resources. The second experiment tests GPU-scaling by repeating the segmentation stage alone on the 34 GB, 10-cells-per-tile grid using 1, 2, 4 or 8 of the available GPUs. The final experiment executes the pipeline on *N* = 16, 64 and 256 tiles (2.1, 8.6 and 34 GB) at 10 cells per tile inside a “low-power” container limited to 16 GB of host RAM, 8 cores and one GPU whose allocator was capped at 4 GB.

Wall time is near-linear in data size (Extended Data Fig. 6a). The fitted log–log slopes are 0.85, 0.88 and 0.92 at 1, 10 and 100 cells per tile, and 137 GB at 10 cells per tile completes in 100 min. This machine therefore processes roughly 50 to 100 GB of data per hour, depending on the object density. Extended Data Fig. 6b shows that the wall time has a weak dependency on object density. The densest grid holds up to two orders of magnitude more cells than the sparsest but takes less than twice as long. The stitching and segmentation stages dominate the running time, each about 40% of the total at 137 GB (Extended Data Fig. 6c), and scale linearly with the data (slopes 1.0 and 0.89). Registration, which runs at atlas resolution, depends only weakly on size (slope 0.42). The statistics stages scale with the number of segmented objects with slope 0.86, and at 100 cells per tile they take 60 min of the 149 min total on 137 GB.

Segmentation inference scales linearly with the number of GPUs (Extended Data Fig. 6d). The stage timer covers two parts: (1) the windows of the segmentation stage of Fig. 5a, i.e. the “actual” segmentation processed in parallel with one worker per GPU, and (2) the consolidation that follows (the association, consolidation and merge stages of Fig. 5a) where labels are associated, remapped and written to disk. The latter runs on the CPU pool and costs the same however many GPUs were used. The whole stage took 30 min on one A6000 and 18, 12 and 9.4 min on two, four and eight; a two-parameter fit *T* (*n*) = *S* + *P/n*, with *S* the fixed CPU consolidation cost and *P* the single-GPU inference cost, reproduces all four runs to within 1.5% with *S* = 6.3 min and *P* = 23.7 min. Subtracting *S* isolates the inference: 23.8, 11.8, 5.9 and 3.1 min on one, two, four and eight GPUs, speed-ups of 2.0×, 4.0× and 7.7×. The fixed 6.3 min is what bounds the speed-up of the stage as a whole, so further gains there would come from the consolidation step rather than from more GPUs. Because only the segmentation stage uses the GPUs, we estimate single-GPU throughput by multiplying the segmentation-stage time of each full-machine run by the measured one-to-eight-GPU ratio of the whole stage (30 vs 9.4 min, 3.2 ×) and keeping the other stages unchanged. On the 34 and 137 GB grids this gives 35 to 53 GB per hour, compared with 55 to 101 GB per hour on eight GPUs. The low-power profile completed every run (Extended Data Fig. 6e,f). Time again scaled linearly (slope 0.96). Here, 34 GB of data, representing 2.1× the RAM cap and 8.6 × the VRAM cap, took 62 min against 23 min on the whole machine. Peak memory is flat in the data rather than proportional to it: the run’s peak host RAM was 8.7, 10.6 and 14.0 GB on 2.1, 8.6 and 34 GB of data, under the 16 GB cap throughout. The first two peaks are set by segmentation and the third by atlas registration, which streams the image under a configurable RAM budget (12 GB here) and is the only stage whose peak rose steeply with the data. Peak GPU memory stayed at 3.8 to 4.3 GB against the 4 GB allocator cap (the small excess is memory outside the capped allocators, such as the CUDA context). ArborSeg therefore processes a volume more than twice the size of the machine’s memory at the same per-gigabyte rate as a volume that fits within memory.

### 5.7 Test and Validation Sample Preparation

The following protocols detail how each volume in Extended Data Table 2 was prepared and imaged. Each subsection names the volumes it produced, so that every row of Extended Data Table 2 maps onto exactly one protocol.

#### 5.7.1 Larval Zebrafish

*Test volume: ZFL-Micro*.

##### Larval Brain IHC

14 day old zebrafish larvae expressing *mpeg1:eGFP* ^117^ to label microglia were fixed using 4% sweet fix (1M sucrose, 1xPBS, and 4% w/v PFA) overnight. Brains were dissected and bleached in 5% H2O2 to quench fluorescence, and permeabilized with -20*^◦^* C acetone. Overnight treatment with 25% Quadrol was used to further reduce autofluorescence.

Brains were then blocked and immunostained with anti-PH3 (1:1000, 3377 Cell Signaling Technology) and anti-GFP (1:1000, Invitrogen A-11120) at 4*^◦^*C for 3 days. Secondary antibodies (1:1000 Alexa 488 goat anti-mouse, Invitrogen A-11001 and 1:1000 Alexa 568 goat anti-rabbit, Invitrogen A-11011) were added and incubated at 4*^◦^*C for 3 days.

##### Larval Brain Imaging

Larval brains were prepared as described in the section above and then mounted in 2% low melting point agarose on 35mm glass-bottom No. 1.5 coverslip dishes (Fisher Scientific). Brains were imaged on an Olympus FV3000 line-scanning confocal microscope with a 20 × */*0.80*NA/*0.6mm WD X-Apochromat objective (Olympus). Z-stacks were acquired with steps of 2–2.5 *µ*m. Brains were stitched with a 15% overlap after acquisition in the FLUOVIEW FV3000 software from 2 or 4 tiles depending on the size of the sample.

#### 5.7.2 Adult Zebrafish

*Test volumes: ZF-Micro40x, ZF-Micro1, ZF-Micro2. Validation volume: ZF-Micro3*.

##### Adult Zebrafish Brain Preparation

Adult fish (about 2 years old) of Casper background ^118^ (1 *mpeg1:eGFP* ^117^ transgenic female for both ZF-Micro1, ZF-Micro2, 1 *mpeg1:eGFP* transgenic female for ZF-Micro40x, 1 male non-transgenic for ZF-Micro3) were euthanized by Tricaine (MS-222) overdose and were decapitated and fixed with 4% sweet fix (1M sucrose, 1xPBS, and 4% w/v PFA) for 24hrs. Brains were dissected then bleached in 5% H2O2 at 37*^◦^* C to reduce autofluorescence, then permeabilized using acetone at -20*^◦^* C. Brains were incubated for 24hrs in 25% Quadrol to quench heme autofluorescence before undergoing blocking and immunostaining with 4c4 antibody (made from a hybridoma, Millipore-Sigma 92092321, 6 days at 1:1000). Brains were washed and stained with secondary antibody (1:1000 Alexa Fluor 647 goat anti-mouse, Invitrogen A-21235)

#### 5.7.3 Mouse Whole Brain

*Test volume: LoSNR-Ast*.

A C57BL/6 mouse at approximately 4 months of age was transcardially perfused with phosphate buffered saline (PBS) and 4% paraformaldehyde (PFA). The Brain was extracted, post-fixed in 4% PFA, and washed with PBS. To prepare for immunofluorescence staining, the sample was bleached in 5% H2O2 and decolorized in dichloromethane (DCM). Next, the brain was blocked overnight in 2% normal donkey serum (Jackson Labs # 017-000-121), 0.08% Triton X-100, and 5% dimethyl sulfoxide (DMSO). The sample was immunostained with glial fibrillary acidic protein (GFAP) antibody conjugated to Alexa Fluor 488 fluorescent probe (1:200 Dilution, Invitrogen # 53-9892-82) for five days.

#### 5.7.4 iPSC-derived Brain Organoid

*Test volume: hIPSC-Ast*.

hiPSCs (DS2U, WiCell) were maintained on six-well plates coated with Cultrex (R&D Systems™, Cat#3434-010-02) according to manufacturer’s instructions in mTeSR™ Plus (STEMCELL TECHNOLOGIES™, Cat#100-0276) and passaged using ReLeSR™ (STEMCELL TECHNOLOGIES™, Cat#100-0483) passaging reagent every 4-6 days at 70-90% confluence.

Neural organoids were generated and maintained using a previously published protocol ^119^ with the following modifications: On day -1 organoids were plated in mTeSR+ supplemented with 10*µ*M Y-27632 (TOCRIS, Cat#1254). From days 0-6, organoids were cultured in Neural Induction Medium (DMEM-F12 (Gibco™, Cat#11320033), 20% KnockOut™ Serum Replacement (Gibco™, Cat#10828028), 1x MEM-NEAA (Gibco™, Cat#11140050), 0.5x GlutaMAX (Gibco™, Cat#35050061), 1x Antibiotic-antimycotic (Gibco™, Cat#15240062) supplemented with 10*µ*M SB431542 (Biogems, Cat#3014193) and 100nM LDN193189 (Selleckchem, Cat#S2618). Days 6-200 followed the protocol as published. Additionally, organoids were halved with a scalpel at days 60 and 90 to reduce necrotic core formation. Neural organoids were harvested at day 200 in culture and fixed in 4% PFA overnight at 4*^◦^*C, then stored in PBS at 4*^◦^*C.

Neural organoids were immunohistochemically labeled with mouse anti-GFAP 1:50 (Sigma-Aldrich, Cat#MAB3402) followed by secondary antibody donkey anti-mouse Alexa Fluor™ 647 1:50 (Invitrogen, Cat#A-31571).

#### 5.7.5 Clearing and Imaging

##### Brain and Neural Organoid Clearing

Clearing and refractive index matching was done via an alcohol and Ethyl Cinnamate (EtCi, Sigma-Aldrich 112372-100G) based method similar to that of Masselink et al.^120^. Zebrafish brains and organoids were individually mounted in 1.5-2% low melting point agarose (Lonza SeaPlaque cat #50101) after immunostaining and before dehydration. A 1ml syringe was used as a mold, then the agarose plug with embedded tissue was removed after solidifying. Mouse brains were not agarose embedded. Samples were dehydrated in a gradient of 30%/50%/70%/100% methanol with a minimum of 3 hours for each step, then placed in fresh 100% methanol overnight. Samples were then put in 100% EtCi to clear a minimum of 24 hours.

##### Whole Cleared Brain and Neural Organoid Imaging

Brains were imaged with custom-built lightsheet microscopes. Samples ZF-Micro1, ZF-Micro2, LoSNR-Ast and ZF-Micro3 were imaged on a custom high-speed multi-directional light-sheet microscope ^115^ utilizing solid immersion meniscus lenses ^121,122^ and a high-magnification multi-immersion lens (Special Optics 54-12-8, NA 0.7). The beam waist size for this system is 2.5*µ*m. The neural organoid sample hIPSC-Ast was acquired on an aberration-corrected axially swept light-sheet microscope ^114^ and utilized the same high-magnification multi-immersion lens. Both systems utilize a four-line Toptica laser (405, 488, 568, 647 nm). Tiled Z-stacks were taken of the entire brain, with 2.5*µ*m plane spacing and 20% tile overlap.

#### 5.7.6 Mouse Brain Section

*Application: mouse coronal section (Figure 1f)*.

A 16-week (4 month) old female C57BL/6 mouse (Jackson Laboratories) was transcardially perfused with cold 1X PBS followed by 4% paraformaldehyde in 0.1M phosphate buffer. The brain was extracted and post-fixed in 4% paraformaldehyde for 24 hours, followed by cryoprotection in 30% sucrose in PBS. 30 µm coronal brain sections were cut on a Leica CM3050S cryostat and stored free-floating in 1X PBS prior to immunohistochemistry. Immunostaining for microglia was performed in 5% normal goat serum blocking solution with 0.1% Triton X-100, using chicken anti-Iba1 (Abcam, AB318302) 1:500 followed by goat anti-chicken Alexa Fluor 488 (Abcam, AB150169) 1:1000. The sections were mounted and coverslipped in a mounting medium containing DAPI. Tiled, z-stack images of whole sections were taken at 20X on a Zeiss AXIO Vision Imager M1 epifluorescence microscope, with 16 z-planes, 1 micron apart.

#### 5.7.7 Mouse Neurons

*Test volume: Mus-RGC; application: mouse retinal ganglion cell (Figure 1e)*.

The retinal ganglion cell images of the Mus-RGC test volume are from Vlasits et al. ^116^ and were prepared and imaged as described. The dye-filled retinal ganglion cell of Figure 1e was prepared by the same methods ^116^, with the following differences. The fill was visualized with streptavidin-conjugated Alexa Fluor 647, and the retina was imaged on a Zeiss LSM 980 with an LD LCI Plan-Apochromat 40 × /1.2 Imm Korr DIC M27 objective using Airyscan. The higher resolution of Airyscan imaging likely makes the dendrites appear thinner than in the Mus-RGC volumes.

#### 5.7.8 Mouse Oligodendrocyte Precursor Cells

*Application: oligodendrocyte precursor cells (Figure 1d)*.

##### Tissue processing and staining

4-month Matn4-eGFP mice (JAX #040773) ^123^ were deeply anesthetized using isoflurane before being perfused with 10 mL of 1X PBS, and then 10 mL of 4% PFA in 1X PBS. After perfusion the tissue was harvested and post fixed in 4% PFA for 12-16 hours. Tissue was then washed with 1X PBS before being sectioned to 40 µm thickness using a vibratome (Leica VT1000 S) and then stored free floating in 1X PBS. Sections were then blocked with 5% NDS (Jackson Laboratories, 017-000-121) in PBS-Triton (0.5%) for 1 hour at room temperature before being placed into primary antibody solution (chicken anti-GFP [1:500; abcam Ab13970] in blocking solution) for 48h at 4C°. After primary incubation, tissue was washed with PBS-Triton (0.5%), before secondary incubation with donkey anti-chicken 488 (A78948; ThermoFisher [1:500] in blocking solution) for 4 hours at room temperature. Tissue was then washed with 1X PBS before being mounted to slides (Fisher, 12-550-15) and dried before being washed with DI water. Coverslips (#1.5, Fisher; 12541033)) were applied with fluoromount-G mounting media (ThermoFisher; 00-4958-02).

##### Tissue imaging

Imaging was performed on a Zeiss LSM 780 laser-scanning confocal microscope mounted on an Axio Observer inverted stand and controlled with ZEN software (Carl Zeiss; ZEN black, v14.0.18.201). Layer 4 of visual cortex was imaged with a Plan-Apochromat 40 ×/1.4 NA oil-immersion DIC M27 objective with a pinhole size of 1 airy unit and imaged at Nyquist resolution settings (pixel x/y dimensions 94.1 nm with 3,764 pixels^2^/ frame and 260 nm Z-step). Alexa Fluor 488 and Alexa Fluor 594 were excited with the 488 nm line of an argon laser and a 561 nm DPSS laser, respectively.

#### 5.7.9 Human Microglia

*Test volume: Hu-Micro; applications: human cortical microglia (Figures 1c and 6e,f)*.

The human cortical microglia are 12 confocal stacks from two donors (A and B), and the Hu-Micro test volume is one layer 2/3 stack from a third donor (C). Donor demographics are provided in Supplementary Table 6. Briefly, donors A and B were two females at or over the age of 89 years, and donor C was a male aged 84 years. Sections of the middle frontal gyrus, 15 µm thick, were deparaffinized as described previously ^124^. Immunohistochemistry proceeded largely as described there ^124^, with the following exceptions. Diva Decloaker (Biocare Medical DV2004) was used for antigen retrieval following the manufacturer’s instructions, and slides were cooled for 20 minutes on the benchtop after antigen retrieval. Primary antibodies were applied overnight at 4 *^◦^*C and included Iba-1 (1:250; Abcam ab5076), pan-amyloid beta (1:500; Cell Signaling 38424), AT8 (1:250; Thermo Fisher MN1020) and MAP2 (1:500; Abcam ab92434). After washing, secondary antibodies were applied at 1:500 (Invitrogen A-31572, A-11055, A78952 and A-21203). Autofluorescence was quenched with TrueBlack (Biotium), and slides were coverslipped with Fluoromount including DAPI (Southern Biotech 0100-20). Stained slides were imaged on a Leica SP8 confocal microscope using standardized settings.

**Supplementary Table 6.** Human donor demographics. Donors A and B of Figures 1c and 6e,f; donor C provided the Hu-Micro test volume (Extended Data Table 2). PMI: post-mortem interval; ADNC: Alzheimer’s disease neuropathologic change.

| Donor | Sex | Age at death (yrs) | PMI (h) | Cognitive status | ADNC | Thal phase | Braak stage | CERAD score |
|---|---|---|---|---|---|---|---|---|
| A | Female | 89 | 5.08 | No dementia | 2 | 3 | 5 | 3 |
| B | Female | 90+ | 6 | Dementia | 3 | 5 | 5 | 2 |
| C | Male | 84 | 3.91 | No dementia | 1 | 3 | 2 | 0 |

## Data availability

Requests for early access can be directed to the corresponding authors.

## Code availability

Requests for early access can be directed to the corresponding authors.

## Acknowledgements

We thank Max Schwarz for helpful discussions on the Zarr data format, and Isabel C. Smith and Vanessa Souders for their assistance with the annotation of the Hu-Micro test volume. We are grateful to the Hitchcock lab at University of Michigan for sharing the 4C4 antibody. G.B. is funded by a Morgridge Postdoctoral Fellowship. This project was supported by a Simons Foundation Collaboration on Plasticity and the Aging Brain Fellows to Faculty award to E.M.H. K.M. was supported by a University of Wisconsin Hilldale Undergraduate Research Fellowship. M.S. is supported by a grant from the Brain Research Foundation, and M.M. is supported by the University of Colorado Boulder Undergraduate Research Opportunities Program. M.J. and A.B. are supported by NIH-NICHD R01 HD106197. N.K. and K.P. were supported by NIH grant K22AG082712 and the Warren Alpert Foundation. J.M.B. and A.L.V. were supported by a Research to Prevent Blindness Career Development Award and NIH grant 5P30EY001792-46.

## Author contributions

G.B., J.C.C. and E.M.H. conceived the project, and wrote and edited the manuscript. G.B. developed the simulator, the segmentation network and the analysis pipeline, trained the models, performed the analyses and prepared the figures. A.R.R. beta-tested software and collected and processed data. G.B., E.M.H., A.R.R., and N.K. annotated data. K.M. performed hyperparameter tuning for Cellpose (Extended Data Fig. 3) and CellSeg3D (Supplementary Table 5). A.M.F., A.R.R., and E.M.H. provided adult zebrafish data. I.P. provided larval zebrafish data. M.M. and M.S. provided mouse brain slice data. M.J. and A.B. provided neural organoid data. N.K. and K.P. provided human brain data. N.C. provided mouse astrocyte data. J.M.B. and A.L.V. provided mouse retinal ganglion cell data. A.F. and L.C. provided oligodendrocyte precursor cell data. All named authors contributed to manuscript editing. J.C.C. provided computational resources. J.C.C. and E.M.H. supervised work and provided funding.

